# Template Learning 2: structured domain randomization and on-the-fly simulation for particle picking in cryo-electron tomography

**DOI:** 10.64898/2026.12.10.772825

**Authors:** Inzhu Tanoz, Jean-Yves Tinevez, Mikhail Eltsov, Mohamad Harastani

## Abstract

Particle picking is a bottleneck in cryo-electron tomography (cryo-ET): template matching is slow and prone to false positives, whereas supervised deep learning requires target- and dataset-specific annotations. Template Learning trains networks on simulations generated from target structures alone, but its first version relied on user-defined crowding and target abundance, while costly atomic-level physics-based simulations limited the range of acquisition settings. Here, we present Template Learning 2 (TL2), which addresses these limitations. First, self-configuring structured domain randomization assembles clean specimen volumes from templates of one or more targets, varying target composition, conformation, abundance and crowding. Second, the cryo-ET forward model is simulated on the fly per training patch, with resampled acquisition parameters. A network (here, DeepFinder) is trained in approximately one day on a single GPU and can be used directly or fine-tuned on experimental annotations. On EMPIAR-10988 phase-plate tomograms, simulation-only networks detected ribosomes nearly as accurately as DeePiCt and DeepFinder trained on eight annotated tomograms (median per-tomogram F1 of 0.77 across three models versus 0.79–0.83), outperforming them after fine-tuning on two annotated tomograms for ribosomes (0.85) and eight for the rarer fatty acid synthase (0.54 versus 0.46). For nucleosomes, varying crowding and abundance increased mean recovery of expert annotations from 69% to 89% on purified chromosomes and from 35% to 63% *in situ*. On the phantom dataset of the Chan Zuckerberg Imaging Institute CryoET Object Identification challenge, a simulation-pretrained network fine-tuned on seven training tomograms outperformed the organizers’ supervised DeepFinder and DeepETPicker baselines (F4 of 0.72 versus 0.57 and 0.68).

**Graphical abstract:** 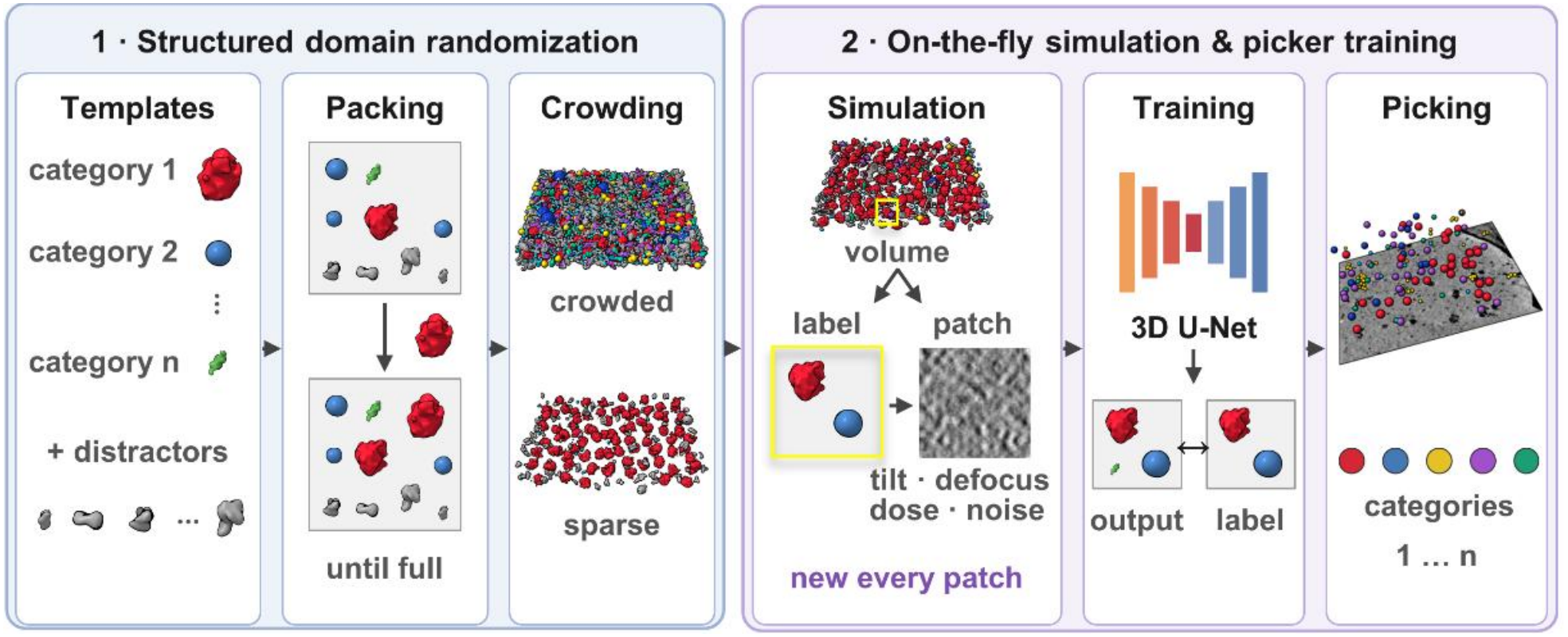

**Highlights:**

- Template Learning 2 trains cryo-ET particle pickers from structures alone
- Structured domain randomization varies conformation, abundance and crowding
- On-the-fly simulation draws new acquisition parameters for each training patch
- Simulation-only models pick ribosomes nearly as well as supervised networks
- Fine-tuning on a few annotated tomograms surpasses supervised baselines

## Introduction

Cryo-electron tomography (cryo-ET) images macromolecules in three dimensions inside vitrified cells, in a close-to-native state [1]. Because individual tomograms are noisy and distorted by the missing wedge, higher-resolution structures are obtained by subtomogram averaging (STA), in which many copies of a macromolecule or a complex are extracted, aligned, and averaged [2]. STA, like any downstream analysis on macromolecules, starts from their localization in the cell, a process known as particle picking, which remains a major bottleneck in the cryo-ET workflow [3]. Copies that are missed weaken the average and distort counts and spatial statistics, and false positives additionally complicate classification and the analysis of compositional and conformational variability. For most targets, picking is still done by 3D template matching (TM), which cross-correlates a reference structure with the tomogram at every position and in every sampled orientation [3].

The difficulty of picking particles depends on where they sit. Membrane-bound and transmembrane proteins, filaments, and lattices follow a geometry that can be annotated first, which restricts the region and the orientations to be searched, or even allows picking to be replaced by oversampling of the annotated geometry [4–7]. Particles that are not tied to any such geometry, referred to here as floating particles, must be searched for throughout the tomogram and in all orientations, and it is for them that the limitations of TM are most severe. The cost of TM grows with a finer angular step, and the method assumes rigid copies of a single template, whereas most complexes are flexible [3]. Additionally, the TM score often responds to low-frequency contrast from membranes, ice contamination, or neighboring densities in a crowded cell, so that false positives must be curated, especially for small molecules [3,8]. The score also depends on the orientation of the particle relative to the missing wedge: side views of nucleosomes, for example, outscore top views [9]. TM is therefore successful mostly for large complexes such as ribosomes [3], whereas floating particles that are small, elongated, rare, or very abundant remain difficult to pick exhaustively and precisely [8–12].

Deep learning addresses several of these limitations. A trained network localizes particles in a single pass, without searching over orientations. It learns the variability of the target and of its crowded surroundings from training examples and, when its training data cover all orientations, it can mitigate some of the orientation bias of TM [3,9]. Trained on comprehensive annotations of the dataset to be processed, supervised networks such as DeepFinder [13], DeePiCt [14], DeepETPicker [15] and the architectures that emerged from the Kaggle CryoET Object Identification challenge of the Chan Zuckerberg Imaging Institute (CZII) [16–18] can outperform TM. The bottleneck then moves to the annotations: each new target or dataset requires a representative subset of tomograms to be annotated exhaustively, usually by TM followed by manual curation, and a model trained on one dataset loses accuracy on the next [9,14,19]. Pretrained networks distributed by their developers spare users this effort for membranes, filaments and a growing number of common complexes [20–24], but only for structures for which training data have already been assembled. Annotation-free approaches such as TomoTwin [25], MiLoPYP [19] and DISCA [26], and emerging foundation models such as CryoSiam and CryoDINO [27,28], embed the content of a tomogram so that similar densities group together, which opens picking to molecules that were never annotated. Isolating one specific complex then relies on expert curation of the resulting clusters or on further training for that target [3]. For a new molecule, a dedicated picker therefore still requires annotations or expert curation [29]. What users often do have from the start is a structure of the target, e.g., from previous *in vitro* studies, the same information that TM relies on.

Simulation can turn that structure into training data. Simulators built for this purpose, such as PolNet [30] and cryo-TomoSim [31], generate synthetic tomograms designed to resemble experimental ones, together with their ground truth, and networks trained on them were shown to be effective on experimental data. Domain randomization, introduced in robotics [32], takes a different route: rather than making one simulation realistic, it makes the simulations so varied that real data appear to the network as one more variation. The first version of Template Learning brought this principle to particle picking [9]. Targets and their conformational variants were packed in random orientations among unrelated ‘distractor’ macromolecules. The tilt series of each of these all-atom samples was computed by multislice simulation with the physics-based simulator Parakeet [33] under varied acquisition settings, and DeepFinder models trained only on the resulting tomograms picked ribosomes and nucleosomes in experimental data [9]. Yet, this first version had two limitations. Its simulation was costly: every acquisition setting had to be simulated, reconstructed, and stored before training, which limited the training set in the published work to 48 tomograms. In addition, the composition of the sample, i.e., the number of target and distractor macromolecules, was set by hand, so that crowding and target abundance were fixed, and each model was dedicated to one target. Both reduced the efficacy of the trained models on real data.

Here we present Template Learning 2 (TL2), which mitigates these limitations by dividing the simulation into two steps (Fig. 1). Step 1 assembles clean training volumes and their labels from templates of multiple macromolecular categories provided by the user, and Step 2 applies the cryo-ET forward model during training to each patch (a small sub-volume cropped from these volumes) as it is drawn. Four advances follow from our new design. (i) Structured domain randomization [34]. In our adaptation to cryo-ET, to our knowledge the first, the randomization is structured by the properties that differ between specimens: in addition to the composition and conformation of each target, already varied in the first version [9], the crowding of its surroundings and its abundance now change from one volume to the next, and the volumes cover combinations of the two. (ii) Self-configuration. Similarly to nnU-Net [35], every setting of the specimen assembly other than the templates is derived by rules from the molecular weights of the targets and distractors, the number of target categories and the number of clean volumes requested. The composition of each volume, set by hand in the first version, therefore no longer needs tuning, and several targets can share one training set, so that a single model is trained to pick them all. (iii) On-the-fly simulation. The sample ice background, microscope contrast transfer function (CTF), radiation damage, missing wedge, and acquisition-related noise are simulated for every training patch with acquisition parameters drawn anew, so that tens to hundreds of volumes yield hundreds of thousands of training examples (patches) that differ in crop, orientation and acquisition parameters, although they are drawn from the same specimens, and no tomogram is simulated or stored in advance. Rotating each patch before applying the missing wedge presents the same molecules under different missing-wedge orientations, an augmentation that cannot be achieved by rotating reconstructed tomograms, in which the orientation of the missing wedge relative to the sample is fixed [15]. Light augmentations that alter the Fourier space of experimental training tomograms have been applied during training before [21]; to our knowledge, TL2 is the first picker trained with a forward model of the whole acquisition simulated anew for every patch. (iv) Compatibility with supervised training. The simulation is built into the supervised training of DeepFinder [13] as a data augmentation that can be switched off, so it changes only how the training patches are produced, not the network or the way it is trained. The pipeline therefore remains fully compatible with supervised learning: annotated experimental tomograms can replace or follow the simulated volumes, and a simulation-trained model can be used as trained or fine-tuned on a few experimental annotations.

**Fig. 1.**
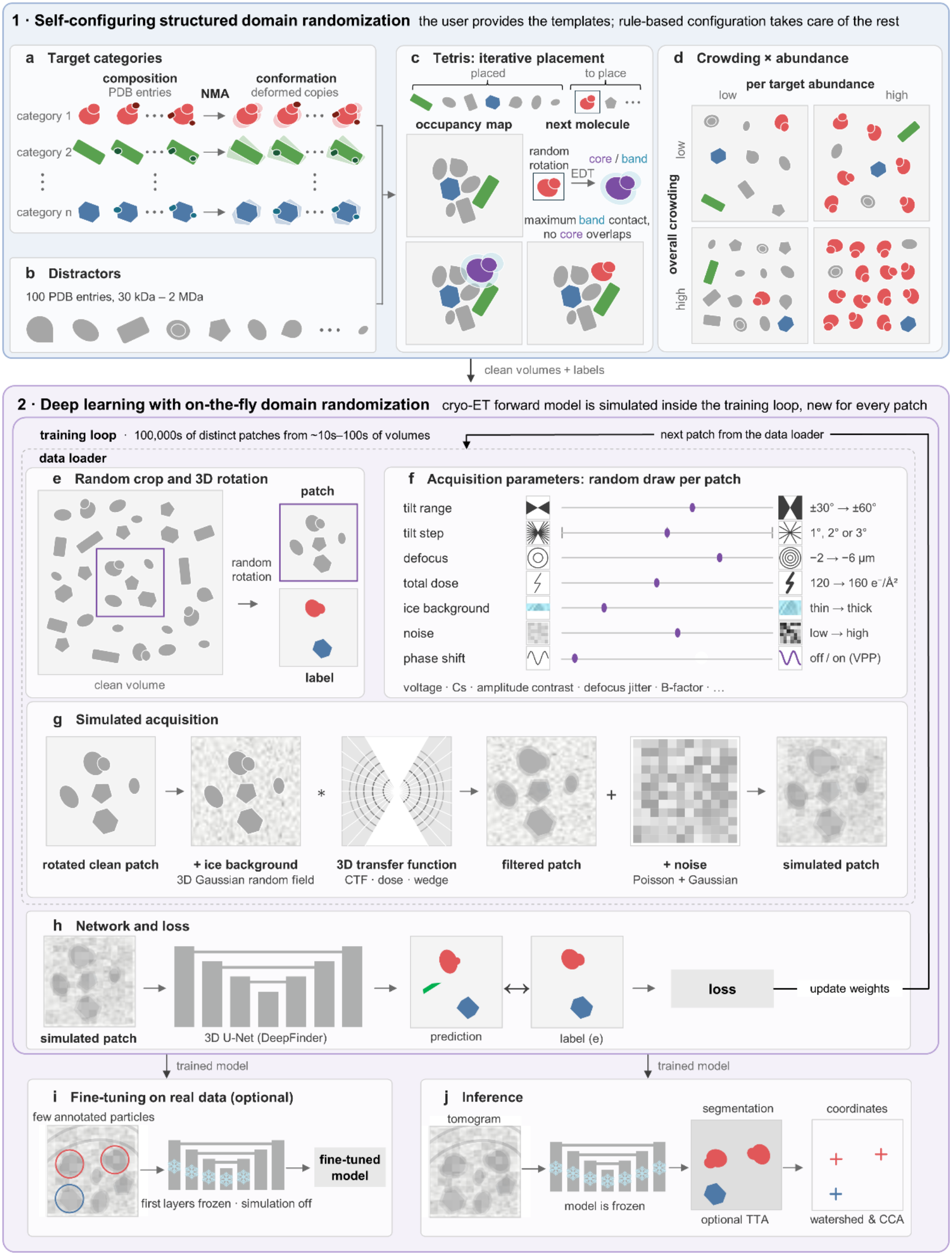
Template Learning 2 overview. **Step 1 (a–d)**, self-configuring structured domain randomization: clean training volumes and their labels are built from user-provided templates, with every other setting derived by rules. **a**, Each template category (any number; three shown) groups one or more PDB entries (composition) with their copies deformed by normal mode analysis (NMA) (conformation; shadows). **b**, 100 PDB entries of 30 kDa to 2 MDa serve as distractors. **c**, The Tetris algorithm places the molecules one at a time (top, molecules already placed and still to place). The next molecule is randomly rotated and its Euclidean distance transform (EDT) defines two masks: core (purple) and a surrounding band (light blue); it is inserted into the occupancy map where band contact is maximal and the core overlaps nothing (bottom), and placement continues until the volume is saturated. **d**, For each template category, emphasized in turn (red in this example), volumes cover the combinations of its abundance (columns; 5– 90% of the particles scheduled for placement by default) and the overall crowding (rows; set by the core and band distances). **Step 2 (e–j)**, deep learning with the cryo-ET forward model simulated on the fly inside the training loop. **e**, Each training patch is cropped around labeled particles in a clean volume and rotated by a random 3D angle together with its label (target masks); the missing wedge is applied afterward (**g**), so every orientation is valid. **f**, Acquisition parameters are drawn uniformly for every patch from user-defined ranges or lists (icons, the two ends of each range; dots, one example draw). **g**, Simulated acquisition: an ice background (3D Gaussian random field) is added, the patch is filtered with a 3D transfer function that combines the per-tilt CTF, radiation damage and the missing wedge (drawn in Fourier space), and Poisson and Gaussian noise are added. **h**, The 3D U-Net (here: DeepFinder, replaceable) learns to predict the label from the simulated patch. As every patch is a new crop, rotation and parameter draw, tens to hundreds of volumes yield hundreds of thousands of distinct simulated patches (advanced data augmentation). **i**, Optional fine-tuning on a few annotated particles in experimental tomograms (circles), with the simulation off and, optionally, the first layers frozen (snowflakes). **j**, Inference: the trained model segments experimental tomograms, optionally with test-time augmentation (TTA); connected component analysis (CCA) with watershed splitting of touching particles gives the particle coordinates (crosses).

We evaluate TL2 on three experimental benchmarks of floating particles. In the *Schizosaccharomyces pombe* tomograms of EMPIAR-10988 [14], recorded with and without a phase plate, networks trained only on simulations pick ribosomes with an accuracy close to that of supervised networks trained on the annotations of this dataset; fine-tuned on two annotated tomograms, they exceed supervised networks trained from scratch on eight. The hollow and far rarer fatty acid synthase (FAS) is picked by the same networks and, once these are fine-tuned on eight annotated tomograms, more accurately than by the supervised networks, although it remains more difficult than the ribosome. For nucleosomes, which the first version picked most completely at intermediate packing densities, varying crowding and abundance in the simulated samples makes picking more exhaustive and more reproducible than fixed settings do, in isolated mitotic chromosomes and *in situ*. On the phantom dataset of the CZII challenge [16,17], our simulation-trained model serves as the starting point for fine-tuning on the seven annotated public training tomograms, after which single networks score above the DeepFinder and DeepETPicker baselines trained by the organizers on the same tomograms.

## Overview

TL2 trains a particle picker from the structures of the targets alone; a small set of manually annotated data can be used for fine-tuning (Fig. 1). The workflow consists of two steps: in Step 1 the training volumes are assembled, and in Step 2 different imaging conditions are simulated for each patch.

**Step 1**. The user provides the atomic models of each target, grouped into one template category per macromolecule; several models of the same macromolecule can optionally be given to vary its composition. Every other setting is then derived by self-configuring rules, so that the simulated specimens are generated with very little user input. Copies of each model deformed along its normal modes are added to vary its conformation (Fig. 1a). The Tetris algorithm packs these templates in random orientations among 100 pre-selected distractor macromolecules from the Protein Data Bank (PDB), which the user can modify, until the volume is saturated (Fig. 1b, c). Each volume emphasizes one template category, whose abundance is varied while the other categories stay at a baseline; for each emphasized category, the volumes span a grid of crowding levels, set by the spacing between molecules, and abundance levels (Fig. 1d). Clean volumes, i.e., noise-free density maps of the packed molecules to which the imaging simulation of Step 2 will be applied, and their labels are written from the positions and orientations of the placed molecules.

**Step 2**. During training, each patch is cropped around a labeled particle in a clean volume and rotated together with its label (Fig. 1e). Acquisition parameters are then drawn anew (Fig. 1f), and the simulation adds an ice background, applies a 3D transfer function combining the per-tilt CTF, radiation damage and missing wedge, and adds noise (Fig. 1g). DeepFinder [13] learns to predict the label from the simulated patch (Fig. 1h). The trained network can be fine-tuned on experimental annotations with the simulation switched off (Fig. 1i). Finally, particle coordinates are extracted from its predictions using connected component analysis (Fig. 1j).

## Methods

### 1. Conformational and compositional variability of the targets

A picker has to recognize its target in every composition and conformation that it adopts in the specimen, whereas a single template shows only one. Step 1 of the pipeline therefore begins by turning each target into a template category: the set of templates of one macromolecule, which together cover both. Compositional variability comes from the atomic models provided by the user, several of which can be assigned to one category. Conformational variability is added by deforming each model with normal mode analysis (NMA), a fast, physics-based method that approximates the molecule as an elastic network of nodes connected by harmonic springs [36]. From a single structure, it predicts the collective motions that the architecture of the molecule allows, whether or not they have been observed in experimental data [37]. Classical NMA is linear: it displaces atoms along straight lines, which distorts the structure at large amplitudes. Non-linear NMA instead extrapolates the modes as rotations and translations of rigid blocks of atoms [38], which preserves the structural integrity of the molecule at larger amplitudes. The low-frequency modes, used here, are known to describe experimentally observed conformational changes of many macromolecules [36,37,39]. For domain randomization, however, the deformed copies need not reproduce the actual conformations of the target: their purpose is to broaden the range of shapes from which the network learns.

Each template is first centered at the origin, so that it and its deformed copies can later be converted into density volumes whose mass is centered in their box. Non-linear NMA is preferred, but software limitations restrict it to smaller templates; the method is therefore chosen automatically from the number of atoms in each template. Templates with fewer than 100,000 atoms are deformed by non-linear NMA based on the rotation–translation block (RTB) approach implemented in AFMFit [40], which is computed at full-atom resolution. Larger templates, and templates for which the non-linear computation fails, are deformed by linear NMA with the anisotropic network model (ANM) implemented in ProDy [41].

To reduce the computational cost, these structures are coarse-grained to their carbon-alpha and phosphorus atoms, as is common for elastic network models, and the resulting modes are interpolated to the full-atom structure. In both cases, the 20 lowest-frequency normal modes are computed by default, excluding the six rigid-body modes (three translations and three rotations). This default is sufficient for asymmetrical structures, whose lowest-frequency modes capture the large-scale collective motions, while higher-frequency modes describe increasingly local ones. For structures that are too large, too symmetrical, or both, such as virus-like particles (VLPs), NMA is slow and low-frequency modes can be inefficient at representing conformational variability. Still, our software allows the user to modify the number of modes to suit each case. The modes are combined with amplitudes drawn uniformly within [−X, X] to generate deformed copies of each template, where the deformation range X sets the extent of the conformational changes. Because each normal mode is normalized over all atoms of the molecule, the average displacement per atom for a given amplitude is inversely proportional to the square root of the number of atoms, so larger molecules require larger amplitudes for comparable deformations. The deformation range is therefore set by default from the molecular weight M of each template as X = 300·√(M / 200 kDa), bounded between 50 and 600, and the user can adjust it if the deformations appear too small or exaggerated. Each template category comprises its original templates and, by default, 70 deformed copies, distributed evenly among them.

### 2. Molecular context: controlling crowding and target abundance

In a tomogram, a target is never seen in isolation: it is surrounded by other molecules, more or less densely packed, and it can be abundant or rare. Step 1 then packs the templates, together with distractor molecules, into volumes in which crowding and the abundance of each target are controlled. To mimic cellular crowding, 100 macromolecules from the PDB serve as distractors and create a complex background. We adapted them from the set compiled for TomoTwin [25], in which they were chosen to be structurally dissimilar and to span a wide range of molecular weights. These distractors vary in shape and size, with molecular weights from ~30 kDa to ~2 MDa. The templates, their deformed copies and the distractors are converted in batch to low-resolution density volumes with the molmap command of ChimeraX [42], run automatically from its command-line interface, each in a cubic box automatically sized according to its atomic model, and positioned by the Tetris algorithm (Supplementary Note S1 and Supplementary Fig. S1). For large hollow particles such as VLPs, the algorithm may attempt to place smaller molecules inside the cavity. To prevent this, a shell-like option fills the interior of the low-resolution volume up to its convex hull, so that the particle is treated as a solid object during the assembly.

Our new version, presented here, introduces two additional sources of variability: crowding and the abundance of the targets. Crowding is controlled by the two distances that define the placement band around each molecule (the insertion distances, described below): the larger they are, the wider the spacing between neighboring molecules and the lower the crowding. Abundance is varied one template category at a time. In each volume, one template category, which we call the emphasized category of that volume, has its abundance set to a chosen level, while the other template categories and the distractors keep the baseline abundance described next. All template categories remain targets of the trained network; the emphasized category differs only in how many of its copies the volume contains.

While composing a specimen, Tetris places both templates and distractors, and their proportions must be balanced, as deep learning benefits from classes of comparable weight. The first version used a single template-to-distractor ratio for this purpose. Because several template categories can now be packed together, we instead establish a balanced baseline by molecular weight: templates and distractors contribute comparable masses, about half each, and the template half is divided evenly among the template categories. The number of copies of each molecule placed per iteration is set accordingly. Each distractor is assigned a copy number inversely proportional to its molecular weight (the molecular weight of the heaviest distractor divided by its own), so that small and large distractors contribute comparable masses. The template categories are scaled in the same way, each receiving a copy number such that all template categories together contribute a mass comparable to that of all distractors, divided evenly among the categories. Starting from this baseline, the abundance of the emphasized category is then increased or decreased.

The abundance of the emphasized category is simply the fraction of the molecules scheduled for placement in each iteration that are copies of this category: at 5%, about one molecule in twenty belongs to it; at 50%, one in two; at 90%, nine in ten. The number of its copies is set to reach this fraction among all scheduled copies, i.e., those of the distractors, of the other template categories and of the emphasized category itself, and the fraction is varied by default in levels between 5 and 90%. The volumes cycle through the combinations of crowding levels, abundance levels and emphasized categories, up to the number of volumes requested by the user.

To position a molecule, we apply a random rotation to it and build a band template at two given distances around its silhouette, the binary mask of the molecule. The inner part of the band, or core, is strongly penalized, which forbids any overlap with molecules already placed, whereas the outer part rewards contact with them, which favors dense packing. The molecule is then placed where this band template best matches the occupancy of the volume: the cross-correlation between the two is computed for all possible positions at once with the fast Fourier transform (FFT), which turns sliding the template over the whole volume into a single multiplication in Fourier space, and its maximum is taken, excluding positions where the molecule would extend beyond the volume. Both the silhouette and the band leverage the Euclidean distance transform (EDT), which assigns to each voxel of a binary volume its Euclidean distance to the nearest background voxel. In the first version, the insertion shell around each molecule was obtained by morphological dilation of its binarized volume with a ball-shaped structuring element [9]. A single EDT instead gives the distance of every voxel to the molecule surface, so that shells of any width, here a penalized core and a favored contact band, are obtained by thresholding, without repeating a morphological operation for each distance. This makes the core-and-band placement score possible and keeps the cost independent of the band width. We provide both CPU and GPU implementations, and when several GPUs are available, the Tetris volumes are generated in parallel, one per GPU.

Tetris is iterative. In the first iteration, one copy of each distractor and one template of each category, drawn at random among its original and deformed copies, are positioned, so that every distractor and every template category is present at least once in each volume. In each subsequent iteration, the algorithm goes through the list of molecules, shuffled once per volume so that templates and distractors are interleaved, and attempts to place for each molecule the number of copies set by its molecular weight and, for the emphasized category, by its abundance, both described above. Every successful placement updates the occupancy of the volume, and the next molecule is positioned with respect to it. When crowding is low, abundance is high and the emphasized molecule is large, positioning becomes difficult; to fill the volume as much as possible under the imposed constraints, each placement attempt therefore tries two random rotations before it is counted as failed. Saturation is detected separately for two groups of molecules, the emphasized category and all other molecules (the other template categories and the distractors), each with a counter of consecutive failed attempts that is reset by any successful placement within the group. Because the smallest molecules can still fit in the last free spaces, notably near the borders of the volume that larger molecules cannot reach, a single small template category could otherwise become overrepresented in clusters. To prevent this, each template category, including the emphasized one, is paused while its share of all placed particles exceeds 1.1 times its scheduled share. A paused category is not counted as failing and resumes once the placement of other molecules brings its share back below this limit. The algorithm stops when both groups are saturated or after a maximum number of iterations. If more molecules are needed, a grind mode resets the saturation of both groups at the start of every iteration, which fills the remaining small gaps, mostly with smaller molecules. Grind mode was not used in any of the experiments presented here. Because each attempt draws new random rotations and keeps the first one that fits, tightly packed regions could favor orientations that fit their gaps; we did not quantify this possible bias.

For each volume, a segmentation mask is generated for every template category from the positions and orientations of the placed molecules; in the combined mask, voxels where molecules of different categories overlap are excluded.

Once the positions and orientations of all molecules have been computed on the coarse packing grid (16 Å/pixel), the template and distractor volumes are regenerated at the pixel size desired for training, typically that of the experimental tomograms (around 10 Å/pixel; 8–13 Å/pixel here), with the ChimeraX molmap command. The Tetris volumes are then reassembled at this pixel size using the coordinates and orientations obtained from the low-resolution positioning.

We generate the training samples as full volumes, once before training, rather than simulating a new specimen for every patch, for three reasons. First, building whole volumes is what makes crowding and abundance controllable: each volume realizes one combination of crowding level, abundance level and emphasized category, so that the training set covers these combinations in known proportions. Second, the placement is the most expensive step of the simulation; computed once, every volume is reused for many different crops, rotations and acquisition simulations during training, so that generating the volumes does not slow training down. Third, a large volume can be inspected directly, which makes it easy to check that the simulated crowding and abundance resemble those of the specimen to be picked. Patches cropped at different positions from a large volume also contain truncated molecules at their edges and neighbors on all sides, as do the patches of experimental tomograms at inference.

### 3. Acquisition variability: simulating the microscope and sample behavior for every training patch

The volumes assembled in Step 1 at the target pixel size, which we call clean volumes because they contain only the densities of the packed molecules, are the source of the training data, but they lack what the specimen and the microscope add to an experimental tomogram: ice background, CTF, radiation damage, missing wedge and acquisition-related noise, all of which vary from one dataset to the next. To make the network robust to these conditions rather than tuned to one of them, we integrated a simplified acquisition simulator directly into DeepFinder [13], so that the simulation is applied to each training patch on the fly, as an advanced form of data augmentation.

For each patch, a new set of acquisition parameters is drawn uniformly from user-specified ranges or lists of discrete values: ice background level, maximum tilt angle (symmetric tilt range), tilt step, defocus, per-tilt defocus variation, total electron dose, accelerating voltage, amplitude contrast, spherical aberration, dose-dependent B-factor, phase shift, and Poisson and Gaussian noise levels. Patches are sampled around the labeled particles, with a random shift of their center (at most 13 voxels by default). Before simulation, the clean patch and its label are jointly given a random 3D rotation. Since the missing wedge is applied after this rotation, the patch can be rotated freely without producing a wedge with an inconsistent orientation, which allows augmentations that are not possible on pre-simulated tomograms. In the first version, the vitreous ice, the specimen and the image formation of the microscope were simulated in advance, as complete tilt series that were then reconstructed, with an atom-based multislice simulator [33], which was very expensive and limited how far the domain randomization could be extended; applying a simplified forward model to each patch during training removes this limit.

The simulation then proceeds in three steps. First, a vitreous ice background is added to the patch. It is a 3D Gaussian random field [43], i.e., random noise whose texture is set by its power spectrum, here the sum of two Gaussian components with fixed parameters. Only the strength of this background is randomized: its standard deviation (s.d.) is drawn for every patch as a multiple of the s.d. of the clean patch. Ice thickness is not modeled explicitly; a stronger ice background (higher amplitude relative to the signal) mimics thicker ice, which reduces the contrast of the macromolecules. Second, the missing wedge and the CTF are applied together through a 3D transfer function. The tilts are ordered following a dose-symmetric scheme, with the total dose divided evenly across the tilts. For each tilt, a 2D CTF is computed with its own defocus, randomly perturbed around the central value, and attenuated by an exponential dose-weighting term based on the cumulative dose received at that point of the acquisition. Each 2D CTF is inserted into 3D Fourier space as a central slice oriented at its tilt angle, each of its values being assigned to the nearest voxel of the 3D Fourier grid; where several tilts reach the same voxel, their CTF values (not the Fourier components of the patch) are averaged, and frequencies that no tilt samples are set to zero, which produces the missing wedge, set by the maximum tilt angle, as well as the empty sectors between successive tilts, set by the tilt step. The resulting 3D transfer function, scaled to a maximum absolute value of 1, is multiplied with the Fourier transform of the patch. Third, the s.d. of the signal is measured after the CTF has been applied, and Poisson and Gaussian noise are added with amplitudes expressed as multiples of that s.d. This sets the signal-to-noise ratio (SNR) directly, regardless of the intensity scale of the input, and keeps the signal from being completely flattened. The Volta phase plate (VPP) is modeled within the CTF of the second step and can be switched on or off [44], each setting selecting a different range of phase shifts; with the VPP on, an additional phase shift boosts the contrast of low-resolution features. Lastly, a safe augmentation is built into the simulator: the simulated patch and its label are rotated by 180° around the tilt axis with a probability of 50%, which leaves the orientation of the missing wedge unchanged.

Because these parameters are resampled independently for every patch, this approach takes domain randomization further than a fixed set of pre-simulated tomograms allows: the model sees such a diversity of simulated imaging conditions that the lack of realism of any individual simulation is expected to matter less for learning, an assumption that the Results test on experimental data.

### 4. Additional image variability from conventional augmentations

To extend the variability of the training images beyond what the simulator models, a set of conventional data augmentations [17] can be enabled as an option during training. The geometric transformations consist of 90° rotations, random flips along each axis and small-angle rotations. They were chosen to respect the missing wedge: flips leave it unchanged owing to its symmetry, and 90° rotations are restricted to the plane perpendicular to the beam axis, so that the wedge remains centered on the beam direction, although a 90° rotation exchanges the in-plane direction of the tilt axis; the small-angle rotations also alter its orientation slightly. The intensity transformations consist of brightness and intensity shifts, intensity scaling, contrast and gamma adjustment, additive Gaussian noise, Gaussian blur and a smoothly varying bias field that imitates uneven illumination. The geometric transformations are applied first and the intensity transformations second, each group in a random order for each patch, most of them with a given probability and a random magnitude. When combined with the simulation, they are applied after it, to the final simulated patch, that is, after the ice background, the transfer function, the noise and the 180° rotation, and therefore act on the simulated image as an additional source of variability, which further extends the domain randomization. They are left as an option, so that they can be switched off if training fails with them and enabled again once it has stabilized, as in curriculum learning [45].

### 5. From generalist to specialist: fine-tuning on a few annotations

Our simulations vary many aspects of the domain: the composition and conformation of the targets, their crowding and abundance, the background and the acquisition. With the simplified simulator introduced in this version, this domain randomization is computationally cheap and effective. Even so, it cannot guarantee that a model trained on simulations performs well on every experimental dataset. We therefore regard the simulation-trained model as a generalist, which can be turned into a specialist for the data at hand by fine-tuning on a few experimental annotations. For fine-tuning, the on-the-fly simulation is switched off and the weights of the simulation-trained model are loaded as the starting point. The first layers of a deep network extract general image features, and the last layers make the final decision. When few annotations are available, a common practice is to train only the last layers, at least at first, with a lower learning rate [46]. This keeps the general features learned during pretraining, adjusts the pretrained weights gradually rather than overwriting them, and lowers the risk of overfitting. Once these layers are adapted, the rest of the network can be unfrozen to correct any remaining inconsistencies. Accordingly, the number of trainable last layers and the learning rate can be set by the user. Conventional data augmentations can also be enabled to increase the effective size of the small annotated dataset and further reduce overfitting.

### 6. From segmentation maps to particle coordinates: robust and fast inference

DeepFinder [13], like DeePiCt [14], DeepETPicker [15] and most of the ten winning solutions of the CZII challenge [17], is a U-Net [47], that is, a segmentation network: it picks particles by segmenting either the shape of each molecule or a weak label, such as a sphere, placed at its center. The particle coordinates are then extracted from this segmentation map, as described below. To improve the robustness of the segmentation, we added test-time augmentation (TTA) to the inference step. Each patch of the tomogram is segmented in its original orientation and after each of a set of rotations; each prediction is rotated back to the original orientation, and the voxel-wise class probabilities are averaged. We use 180° rotations around one or all three orthogonal axes. Such a rotation maps the missing wedge onto itself, so that the rotated patches are consistent with the training data. Averaging over several orientations reduces orientation-dependent errors and gives smoother, more reliable score maps, at a computational cost proportional to the number of rotations.

In the original DeepFinder [13], individual macromolecules are located in the segmentation map by mean-shift clustering, which becomes slow for large tomograms containing many particles. We therefore added connected component analysis (CCA) [48] as a faster alternative. Voxels assigned to any particle class are first grouped into connected components, voxels touching through a face, an edge or a corner being counted as connected. A component whose volume is no larger than that of a sphere with the expected particle radius is treated as a single object. Larger components may contain several touching particles and are split by a watershed on the distance transform of the component [22], seeded at its local maxima, which roughly correspond to particle centers and are kept at least half a particle radius apart, so that the split falls at the narrow junctions between touching particles. Sub-objects whose centroids are closer than the particle radius are then merged, the largest absorbing the smaller ones, which reproduces the merging of nearby cluster centers in mean-shift clustering, so that the same radius parameter can be used in both methods and gives a comparable number of detections. Each object is assigned the class of the majority of its voxels, and its coordinates are given by its centroid; its size is recorded so that small objects can be discarded later by the size cutoff (Results, section 1.3).

## Results

### 1. Datasets and benchmarking

We evaluated TL2 on three experimental benchmarks of floating particles. EMPIAR-10988 contains cellular tomograms annotated for two complexes, the ribosome and FAS, and allows a direct comparison with supervised pickers trained on its annotations. Two partially annotated nucleosome tomograms, one of purified chromosomes and one *in situ*, test the effect of varying crowding and abundance. The phantom dataset of the CZII challenge tests a simulation-trained network as the starting point of a supervised model, with scores directly comparable to the challenge leaderboard. Below we describe the data (section 1.1), the simulated training sets and training experiments (section 1.2) and the evaluation (section 1.3).

#### 1.1. Datasets

##### EMPIAR-10988

This dataset has become one of the most widely used benchmarks for particle picking in cryo-ET, in particular for deep learning pickers. It was released with DeePiCt [14], whose authors built its annotations, and has since served to evaluate other methods, including the first version of Template Learning [9]. It contains ten tomograms of *Schizosaccharomyces pombe* cells acquired with the VPP and ten acquired with conventional defocus (DEF), reconstructed at 13.48 Å/pixel. Two complexes are annotated, the 80S ribosome, part of which is bound to membranes, and fatty acid synthase (FAS): 25,311 ribosomes and 731 FAS in the VPP tomograms, and 25,901 ribosomes and 366 FAS in the DEF tomograms. Both complexes lie in the densely packed cytosol, but the ribosome is very abundant, whereas FAS, a barrel-shaped complex of comparable size, is much rarer.

##### Nucleosomes

Two partially annotated tomograms were used: purified *Gallus gallus* mitotic chromosomes (EMPIAR-11969, published with the first version of Template Learning [9]), at 8.3 Å/pixel with 597 nucleosomes annotated manually by an expert for this study, and the *in situ* tomogram of a *Drosophila melanogaster* embryonic brain cell nucleus used to compare Template Learning [9] with supervised DeepFinder [13] and template matching in our previous work (Supplementary Note 5 of [9]), at 8.8 Å/pixel with 666 manually annotated nucleosomes whose subtomograms are deposited in EMPIAR-10679.

##### CZII challenge

The CryoET Object Identification challenge, organized by the Chan Zuckerberg Imaging Institute on Kaggle from November 2024 to February 2025, asked contestants to pick particles of several molecular species in experimental tomograms of a phantom sample [16,17]. The sample was a mixture of purified apoferritin, β-amylase, β-galactosidase, thyroglobulin and VLPs in a cellular lysate enriched for lysosomes, which contributes the ribosomes and provides a crowded, cell-like background of known composition. The competition attracted more than 1,100 participants and nearly 28,000 submissions, and the best models outperformed DeepFinder [13] and DeepETPicker [15] trained on the same data. Its tomograms, ground truth and the winning teams’ annotations have since been released as a public benchmark [17]. The dataset comprises 492 annotated tomograms at 10 Å/pixel, split into a training set of only seven tomograms, reflecting what an expert can reasonably annotate by hand, a public test set of 121 tomograms and a private test set of 364 tomograms, whose annotations were withheld during the competition. The test tomograms are only available in denoised form (CTF-deconvolved and denoised with DenoisET [49]).

#### 1.2. Training experiments

All models used in this study were DeepFinder [13] networks (hardware in Software and computing resources). The simulation, training and inference settings of each experiment are listed in Supplementary Tables S1–S4, and the training sets, data splits, epoch selection and run times are described in Supplementary Notes S2–S4.

For EMPIAR-10988, a single training set containing both complexes was generated with the self-configuring simulator from six ribosome and two FAS atomic models and their NMA variants, packed with 100 distractors into 120 Tetris volumes in which crowding and target abundance were varied over eight levels each (all eight levels of each were used, in 120 of the 128 combinations of crowding level, abundance level and emphasized category: the widest spacing was combined only with abundances of 5–50%), and regenerated at 13 Å/pixel; the segmentation targets were the filled silhouettes of the molecules. Two models were trained from scratch that differ in a single setting, the phase plate being switched on in the simulator for the VPP model and off for the DEF model. No experimental tomogram, annotation or physics-based pre-simulation was used. For each of the two conditions, training was repeated three times from scratch with identical settings to estimate how much the results depend on training stochasticity. The first VPP model and the first DEF model were then fine-tuned on annotated tomograms of their acquisition mode, in three independent experiments per setting, each with a different split: either on two tomograms, one for training and one for validation, and tested on the remaining eight (VPP 2/10 and DEF 2/10 models), or on eight tomograms, seven for training and one for validation, and tested on the remaining two (VPP 8/10 and DEF 8/10 models). For fine-tuning, the on-the-fly simulation was switched off, all layers were trainable and the learning rate was lowered by a factor of 10, from the DeepFinder default of 10^−4^ to 10^−5^.

For nucleosomes, two training sets were generated from the same nine nucleosome structures and their 70 NMA variants, packed with 100 distractors into 60 volumes regenerated at 8 Å/pixel. They differ only in crowding and target abundance, which were varied over eight levels each in the first set (all eight levels of each were used, in 60 of the 64 combinations: the widest spacing was combined only with abundances of 5–50%) and fixed in the second. Three models were trained on each set with identical on-the-fly simulation and training settings.

For the CZII challenge, a simulated training set of the six species of the phantom sample, packed with 100 distractors into 54 Tetris volumes at 10 Å/pixel, was used to train a model that was then adapted to the seven training tomograms of the challenge in a four-stage curriculum, with spherical targets throughout (section 4; Supplementary Note S4).

#### 1.3. Evaluation

All models were applied with TTA, and particles were extracted from the segmentation maps by CCA with watershed splitting of touching particles (Methods, section 6). For EMPIAR-10988, a prediction was counted as a true positive (TP) when it lay within 10 voxels (~135 Å, approximately the radius of both complexes) of an annotated particle of the same class, with one-to-one matching per tomogram; unmatched predictions were counted as false positives (FP) and unmatched annotations as false negatives (FN). As in the first version of the method, two post-processing steps were assessed separately and in combination: masking, which discards predictions outside the cytosol masks provided with the dataset, and thresholding, which discards connected components smaller than a minimum size. The size cutoff was set where the precision and recall curves pooled over the test tomograms intersect, separately for each model, class and mask condition, or, when the curves did not intersect, at the maximum of the pooled F1 score. We report precision (P), recall (R) and F1 pooled over the test tomograms, as mean ± s.d. over the three models, and the per-tomogram F1 scores of the three models pooled and summarized by their median and range (Supplementary Figs S2–S5).

For the nucleosome tomograms, which are only partially annotated, precision cannot be computed, and we report, as in the first version of Template Learning [9], the fraction of expert annotations recovered by each model. A pick and an expert annotation were considered the same if they lay within 53 Å of each other, a value derived from the 110 Å diameter of the nucleosome, with one-to-one matching. Picks from small clusters were then removed, to keep the number of picks low while recovering most of the expert annotations, with one cluster-size cutoff per tomogram shared by the six models (Supplementary Note S3).

For the CZII challenge, the models were applied to the 485 denoised tomograms of the public and private test sets, and their predictions were submitted to Kaggle as late submissions and scored by the platform with the competition metric; the test annotations released since the competition were not used, and the only feedback from the test sets was the two scores returned by Kaggle (Supplementary Note S4), so that the scores are computed as on the leaderboard, with the caveat that our epochs were chosen with both the public and the private score in view. The organizers scored submissions with the F4 score, which weights recall far more than precision because the curated annotations are not exhaustive [17]. A pick was counted as a true positive if it lay within half the particle radius of an annotation, and the final score was a weighted average over five particle classes; β-amylase, the smallest species, is not scored (the organizers could provide only low-confidence annotations [17]; Supplementary Note S4).

### 2. EMPIAR-10988: one simulation-trained model picks ribosomes and FAS

We first benchmarked the method on EMPIAR-10988, in which the 80S ribosome and the much rarer FAS are annotated in ten VPP and ten DEF tomograms (section 1.1). Two DeepFinder [13] models were trained on a single simulated set containing both complexes, without any experimental data, and differ only in whether the phase plate is used in the on-the-fly simulation (VPP and DEF models); each was trained three times, and all results are given for the three replicates (section 1.2).

Each model was applied to the tomograms of its acquisition mode (VPP or DEF), and its picks were post-processed by cytosol masking and a size cutoff, as in the first version of Template Learning [9] and in DeePiCt [14] (section 1.3). Following DeePiCt [14], we report the median F1 score over individual tomograms after both post-processing steps, which allows a comparison with the values reported for DeePiCt [14], DeepFinder [13] and template matching on this dataset (Table 1). The results before and after each post-processing step, the precision and recall curves of every model and a detailed analysis are given in Supplementary Note S5, Supplementary Tables S5–S8 and Supplementary Figs S2–S5.

**Table 1.**
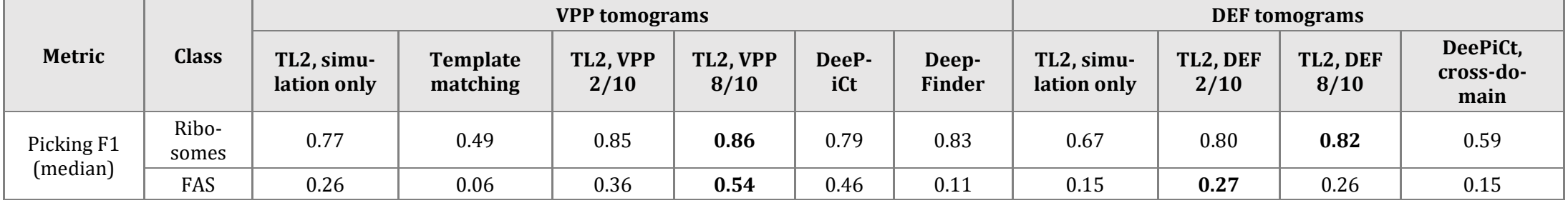
Comparison with DeePiCt, DeepFinder and template matching on EMPIAR-10988. Median per-tomogram picking F1 after cytosol masking and size cutoff. Values for DeePiCt, multi-class DeepFinder and template matching are those reported in the DeePiCt study [14]: DeePiCt and DeepFinder were trained on eight annotated VPP tomograms and tested on the remaining two (three independent experiments), template matching was applied to the ten VPP tomograms, and the cross-domain DeePiCt model was trained on the VPP tomograms and tested on the ten DEF tomograms. TL2 values are from Fig. 3. Because the test tomograms differ between settings, the comparisons are approximate. TL2, Template Learning 2; 2/10 and 8/10, first simulation-only VPP or DEF model fine-tuned on 2 or 8 annotated tomograms of the same acquisition mode and tested on the remaining ones (Results, section 1.2). Bold, best value for each class and set of test tomograms.

#### 2.1. VPP tomograms: ribosomes are picked with high precision, FAS remains difficult

Without post-processing, the three simulation-only VPP models recovered 77% of the annotated ribosomes, at a precision of 0.45, and the FAS picks were dominated by false positives (precision 0.03), most of them outside the cytosol (Supplementary Table S5). Both post-processing steps mainly raised precision. With cytosol mask and size cutoff, the median per-tomogram F1 reached 0.77 for ribosomes (pooled precision 0.77 ± 0.01, recall 0.70 ± 0.12), and recall reached 0.93 on individual tomograms (Fig. 2a, Fig. 3a). This is close to DeePiCt (0.79) and DeepFinder (0.83) trained on eight annotated VPP tomograms, and well above template matching (0.49; Table 1), although no experimental annotation was used for training. FAS remained difficult, with a median per-tomogram F1 of 0.26 (Fig. 2b, Fig. 3b): fewer than a third of the annotated FAS were found, so that FAS picking was limited by recall. This is below DeePiCt (0.46), but above DeepFinder (0.11) and template matching (0.06). Performance was homogeneous across tomograms except for a single tomogram (TS_0008), and one of the three models confused the two classes, which accounts for most of the spread (Supplementary Note S5).

**Fig. 2.**
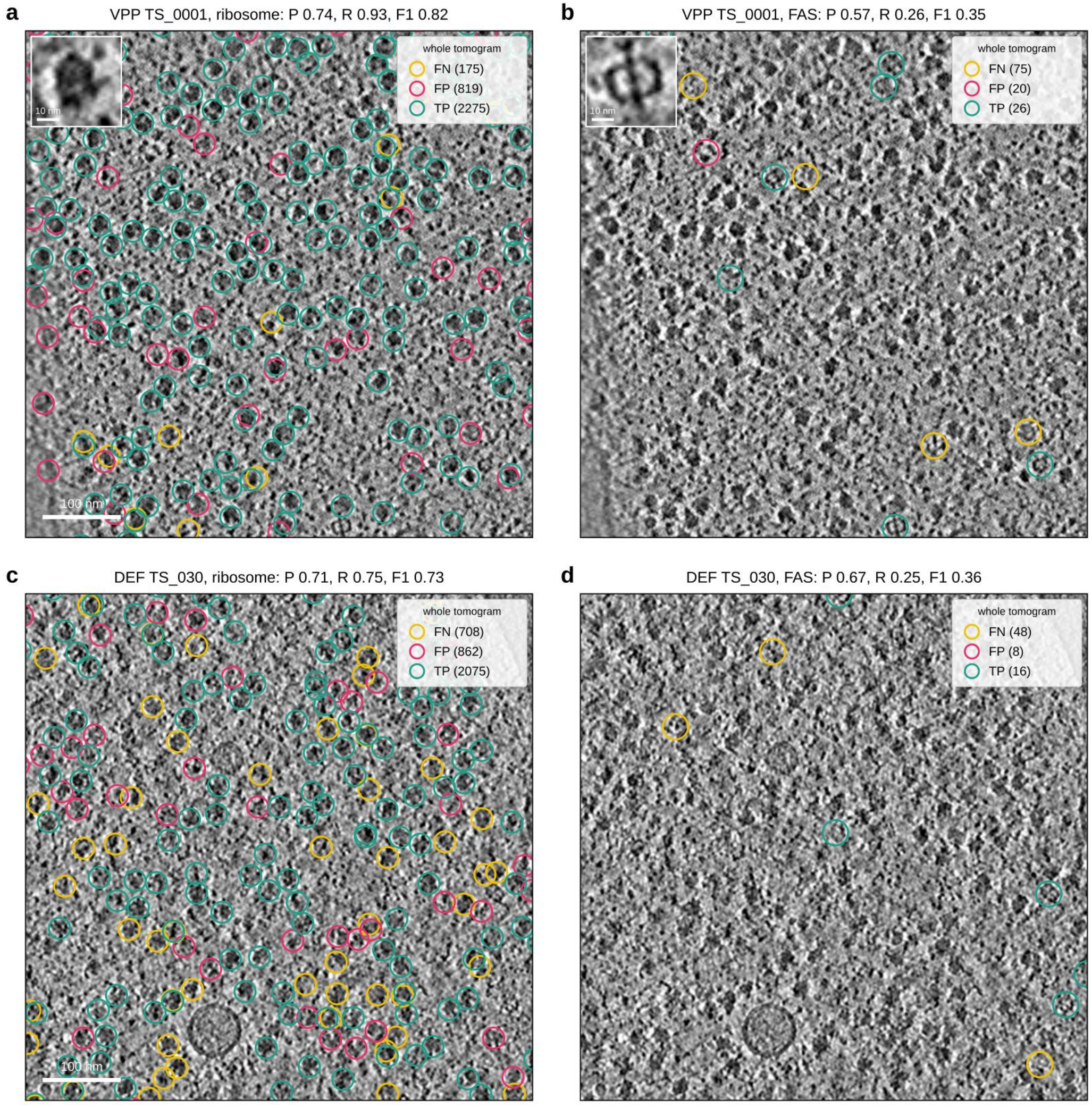
Ribosome and FAS picks of the simulation-trained models on EMPIAR-10988. Picks of the first model (cytosol mask and size cutoff applied; Supplementary Tables S5 and S6) in a representative 480 × 480-voxel region (~650 nm) of one VPP and one DEF tomogram; the same region is shown for ribosomes and FAS. Sum of 7 slices (~94 Å), unfiltered for VPP and Gaussian-filtered (σ = 1 voxel) for DEF. **a, b**, VPP tomogram TS_0001, ribosomes (**a**) and FAS (**b**). Insets, an example of a correctly picked ribosome (**a**) and FAS (**b**) of the same tomogram (sum of 7 slices centered on the particle, ~40 nm box; scale bar, 10 nm). **c, d**, DEF tomogram TS_030, ribosomes (**c**) and FAS (**d**). Green, true positives; magenta, false positives; yellow, false negatives. Circles mark particles whose center lies within 8 voxels (~108 Å) of the displayed slice; the counts in the legends refer to the whole tomogram. P, R and F1 of each panel are computed over the whole tomogram. Scale bar, 100 nm.

**Fig. 3.**
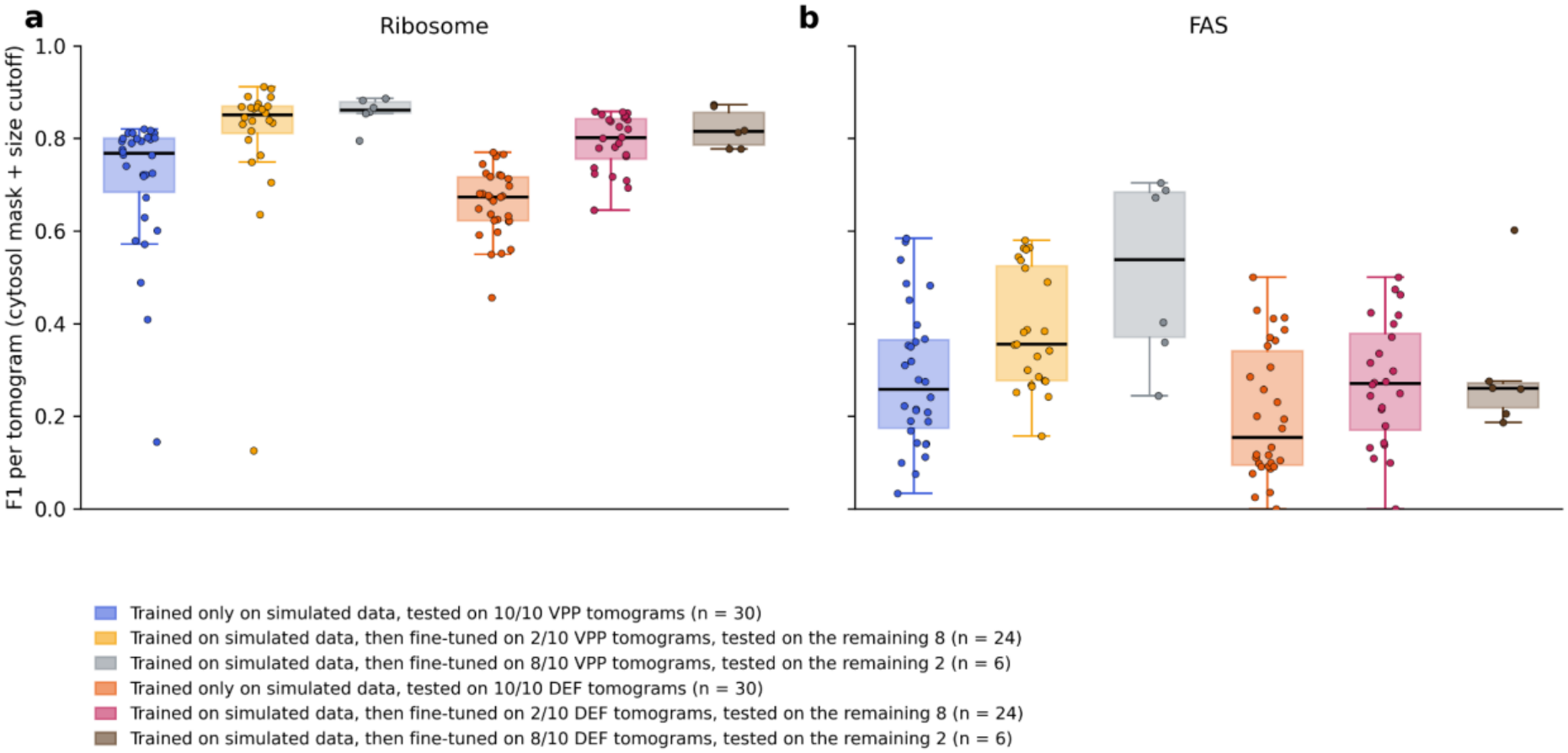
Per-tomogram F1 scores of ribosome and FAS picking on EMPIAR-10988. F1 score of every tomogram after cytosol masking and size cutoff, for ribosomes (**a**) and FAS (**b**), first for the VPP models, then for the DEF models: models trained only on simulated data and tested on the ten tomograms of their acquisition mode (n = 3 models × 10 tomograms), and the first of these models fine-tuned on two (2/10 models; n = 3 × 8) or eight (8/10 models; n = 3 × 2) annotated tomograms of the same acquisition mode and tested on the remaining ones. Black lines, median; boxes, 25th and 75th percentiles; whiskers, 1.5 × interquartile range; dots, individual tomograms.

#### 2.2. Conventional defocus tomograms: ribosome picking holds without phase plate, FAS recall drops

The DEF models, trained on the same volumes with the phase plate not used during the simulation, gave somewhat lower ribosome scores. With mask and cutoff, the median per-tomogram F1 was 0.67 (pooled precision and recall 0.66 ± 0.04), and all tomograms lay between 0.46 and 0.77 (Fig. 2c, Fig. 3a). This is higher than the 0.59 reported for DeePiCt trained on the annotated VPP tomograms and applied to the DEF tomograms (Table 1). For FAS, the DEF models were very conservative: before post-processing, they made only 260–429 FAS picks over the ten tomograms, both TP and FP, for 366 annotated particles, and reached a median per-tomogram F1 of 0.15 with mask and cutoff (Fig. 2d, Fig. 3b), the same as the cross-domain DeePiCt model. As in the VPP tomograms, FAS picking was limited by recall, not by precision (Supplementary Table S6, Supplementary Fig. S3).

#### 2.3. Fine-tuning on two or eight annotated VPP tomograms

Fine-tuning on two annotated tomograms (VPP 2/10 models; section 1.2; Supplementary Note S2) raised the median per-tomogram F1 with mask and cutoff from 0.77 to 0.85 for ribosomes and from 0.26 to 0.36 for FAS (Fig. 3). The largest gain was before post-processing, where the median ribosome F1 rose from 0.57 to 0.79 (Supplementary Table S7). Two of the three VPP 2/10 models also recovered the ribosomes of TS_0008, the most difficult tomogram for the simulation-only models (F1 0.87 and 0.80, against 0.41). The VPP 8/10 models gave a similar score (median F1 0.86, on different tomograms) and improved FAS picking further, to 0.54, mainly by raising recall. The VPP 2/10 models already exceeded DeePiCt and DeepFinder trained on eight tomograms for ribosomes, and the VPP 8/10 models also exceeded DeePiCt for FAS (0.54 against 0.46; Table 1). Because the test tomograms differ between settings and each VPP 8/10 model was tested on only two tomograms, these comparisons are approximate (Supplementary Note S5, Supplementary Table S7, Supplementary Fig. S4). The epoch of the VPP 8/10 models was chosen with the test scores of the first of them in view; these changed little between epochs 20 and 100 (F1 of 0.84–0.87 for ribosomes and 0.53–0.55 for FAS; Supplementary Note S2).

#### 2.4. Fine-tuning on two or eight annotated DEF tomograms

The DEF 2/10 models (section 1.2; Supplementary Note S2) raised the median per-tomogram ribosome F1 with mask and cutoff from 0.67 to 0.80, and the DEF 8/10 models to 0.82 (Fig. 3a, Table 1), well above the 0.59 of the VPP-trained DeePiCt models applied to these tomograms; on the same test tomograms, the pretrained model reached 0.68 and 0.67. As for the VPP model, the largest gain was before post-processing, where the median F1 rose from 0.37 to 0.70, and, unlike in the VPP setting, the three DEF 2/10 models behaved alike (median F1 0.80, 0.82 and 0.79). For FAS, the DEF 2/10 models raised the median F1 from 0.15 to 0.27, mainly by doubling recall, but the DEF 8/10 models gave no further gain (0.26; Fig. 3b). The DEF tomograms contain about half as many annotated FAS as the VPP tomograms, so that the DEF 8/10 models were trained on 235 to 286 FAS and each was tested on only 34 to 113 (Supplementary Note S5, Supplementary Table S8, Supplementary Fig. S5).

### 3. Nucleosomes: varying crowding and abundance makes picking more exhaustive

Nucleosomes are among the most abundant complexes in the nucleus, and their spatial distribution varies widely: chromatin is less compacted in some regions, such as euchromatin, and more compacted in others, such as heterochromatin, so that neighboring nucleosomes range from widely spaced to almost in contact, and a picker has to recognize the same particle in very different surroundings [50].

While applying the first version of Template Learning [9] to nucleosomes, we observed that picking was most complete at intermediate packing, which suggested extending the training data to cover the whole range, from isolated to densely clustered nucleosomes.

To test whether varying crowding and target abundance, the two sources of variability introduced here, improves particle picking, we compared models trained on two synthetic datasets that differ only in whether crowding and target abundance were varied or kept fixed (Methods, section 2; section 1.2). In the varied set, the number of nucleosomes per volume ranged from 32 to 5,013; in the fixed set, it ranged from 1,921 to 2,021. The fixed set thus contained more nucleosomes in total (118,274 against 71,174), but always in the same packing.

The three models trained with varied crowding and abundance recovered 87.8–91.1% of the expert annotations on the chicken chromosomes (89.3 ± 1.7%) and 60.7–64.4% *in situ* (62.6 ± 1.9%), against 63.1–78.4% (68.8 ± 8.3%) and 29.4–38.9% (34.6 ± 4.8%) for the three models trained with fixed settings (Table 2), keeping only the picks that passed the cluster-size cutoff (Supplementary Note S3). The least exhaustive varied model recovered more expert annotations than the most exhaustive fixed model on both tomograms. The gain was larger *in situ* (28 percentage points) than on the purified chromosomes (20 points), and the varied models were consistent with each other (s.d. 1.7–1.9 against 4.8–8.3 points). The expert annotations missed by the fixed models were spread over the whole chromatin region rather than concentrated in one area (Fig. 4). The varied models also made more picks than the fixed ones, 5,065–5,680 against 3,191–4,282 on the chicken chromosomes and 15,955– 17,359 against 5,520–10,002 *in situ*.

**Table 2.** Recovery of partial expert nucleosome annotations by DeepFinder models trained on synthetic data with varied or fixed crowding and target abundance (Supplementary Tables S2–S3; epoch 50). Recovered: percentage of expert annotations matched one-to-one to a pick within 53 Å (6.4 voxels on the chicken chromosomes, 6.0 voxels *in situ*). Picks from small clusters are removed (Supplementary Note S3). Mean ± s.d. over the three models of each training set.

| **Synthetic data** | **Replicate** | **Chicken chromosomes: picks** | **Chicken chromosomes: recovered (of 597)** | ***In situ*: picks** | ***In situ*: recovered (of 666)** |
|---|---|---|---|---|---|
| Varied | 1 | 5,065 | 87.8% | 15,955 | 62.6% |
| Varied | 2 | 5,680 | 91.1% | 17,359 | 64.4% |
| Varied | 3 | 5,412 | 88.9% | 16,847 | 60.7% |
| Varied | mean ± s.d. | 5,386 | 89.3 ± 1.7% | 16,720 | 62.6 ± 1.9% |
| Fixed | 1 | 4,282 | 78.4% | 10,002 | 38.9% |
| Fixed | 2 | 3,583 | 65.0% | 8,792 | 35.4% |
| Fixed | 3 | 3,191 | 63.1% | 5,520 | 29.4% |
| Fixed | mean ± s.d. | 3,685 | 68.8 ± 8.3% | 8,105 | 34.6 ± 4.8% |

**Fig. 4.**
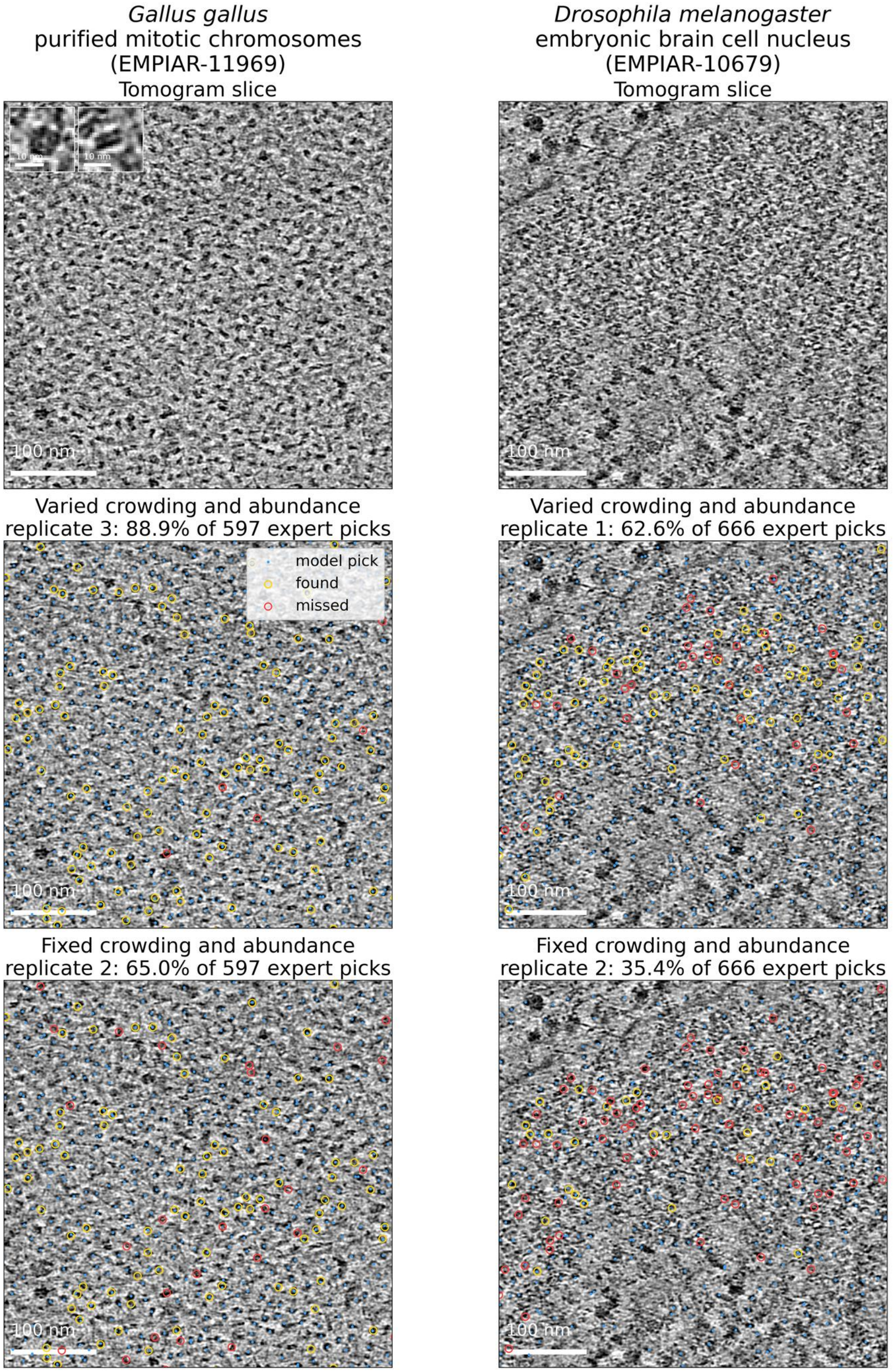
Expert nucleosome annotations recovered by models trained with varied or fixed crowding and abundance. Left column, *Gallus gallus* purified mitotic chromosomes (EMPIAR-11969, 8.3 Å/pixel); right column, *Drosophila melanogaster* embryonic brain cell nucleus (EMPIAR-10679, 8.8 Å/pixel). Each panel shows the same representative 550 × 550-voxel region. Top row, tomogram slice without annotations; insets (top left), one expert-annotated nucleosome representing the top view (left) and another representing the side view (right) (average of 3 slices; scale bar, 10 nm); middle row, the model with the median recovery among the three trained on varied data; bottom row, the same for fixed data (varied data: replicate 3 on the chicken chromosomes and replicate 1 *in situ*; fixed data: replicate 2 on both tomograms; Table 2). Average of 7 slices centered on the median height of the expert annotations, Gaussian-filtered (σ = 1 voxel). Blue dots, model picks after the cluster-size cutoff; yellow circles, found (expert annotations recovered by the model); red circles, missed (expert annotations not recovered). Markers show particles whose center lies within 53 Å of the displayed slice; the percentages refer to the whole tomogram. Scale bar, 100 nm.

### 4. CZII challenge: a curriculum from simulations to experimental annotations

Finally, we asked whether a simulation-trained network can serve as the starting point of a supervised model on the phantom dataset of the CZII CryoET Object Identification challenge [16,17], in which six species are picked from a training set of only seven annotated tomograms and five of them are scored (sections 1.1 and 1.3). Because the challenge annotations are particle centers without orientations, all training targets were spheres. Rather than training on the final task directly, we followed a curriculum [45], in which the task became progressively harder over four stages, each starting from the weights of one model of the previous stage (Fig. 5, Table 3; Supplementary Note S4).

**Table 3.** Kaggle scores of the CZII models at each stage of the curriculum. F4 score, weighted over the five scored species, on the private (364 tomograms) and public (121 tomograms) test sets. Each stage started from the model marked † of the previous stage. Stages 1–2: simulated volumes only; stages 3–4: the seven training tomograms of the challenge (six for training, one for validation). The epochs were chosen with the Kaggle scores in view (see text). Reference scores are the private test scores reported for the challenge [17]: DeepFinder and DeepETPicker trained by the organizers on the seven training tomograms with default settings (model with the best public score), the U-Net of the organizers pretrained on the synthetic challenge data with expanded augmentation, and the winning ensemble.

| **Model** | **Replicate** | **Private score** | **Public score** |
|---|---|---|---|
| **Stage 1 · simulations, sphere radius 6 voxels (VLP 12), random shift 5, phase shift 40–90°, epoch 150** |  |  |  |
| TL2, simulation only | 1 | 0.342 | 0.354 |
| TL2, simulation only | 2 † | 0.425 | 0.432 |
| TL2, simulation only | 3 | 0.361 | 0.368 |
| **Stage 2 · simulations, sphere radius 4 voxels, random shift 13, phase shift 20–60°, epoch 170** |  |  |  |
| TL2, simulation only | 1 | 0.470 | 0.482 |
| TL2, simulation only | 2 † | 0.498 | 0.511 |
| TL2, simulation only | 3 | 0.470 | 0.483 |
| **Stage 3 · transfer, last two layers trained, patch 64<sup>3</sup>, learning rate 10<sup>−4</sup>, epoch 120** |  |  |  |
| TL2, transfer | 1 | 0.544 | 0.558 |
| TL2, transfer | 2 † | 0.532 | 0.548 |
| TL2, transfer | 3 | 0.527 | 0.540 |
| **Stage 4 · fine-tuning on extended annotations, all layers, learning rate 10<sup>−5</sup>, epoch 110** |  |  |  |
| TL2, fine-tuned | 1 | 0.720 | 0.724 |
| TL2, fine-tuned | 2 | 0.721 | 0.730 |
| TL2, fine-tuned | 3 | 0.722 | 0.726 |
| **Reference private scores** [17] |  |  |  |
| DeepFinder | – | 0.567 | – |
| DeepETPicker | – | 0.676 | – |
| U-Net pretrained on synthetic data | – | 0.71 | – |
| Challenge winner (ensemble) | – | 0.788 | – |

**Fig. 5.**
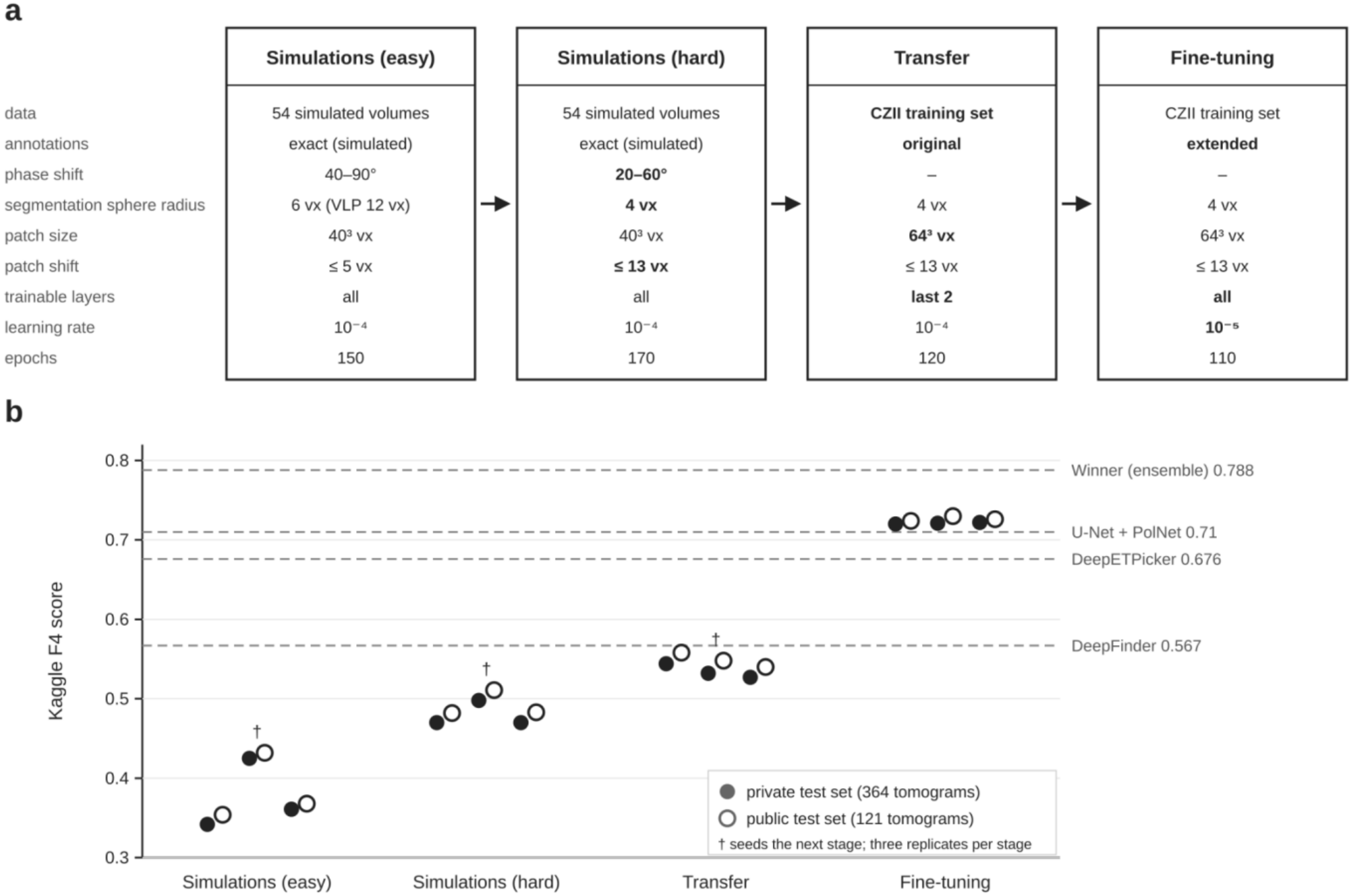
Curriculum from simulations to experimental annotations on the CZII challenge. **a**, The four training stages, each started from replicate 2 (†) of the previous one. The two simulation stages use the 54 simulated volumes with the on-the-fly simulation, first with large targets (easy), then with small ones (hard). Transfer and fine-tuning use the seven training tomograms of the challenge with the simulation switched off; before fine-tuning, particles missing from the ground truth were added to the annotations. Each box lists the settings of the stage; values in bold changed from the previous stage. **b**, Kaggle F4 scores of the three replicates of each stage on the private (filled) and public (open) test sets. Dashed lines, private scores reported by the organizers [17]: DeepFinder and DeepETPicker trained on the seven training tomograms, their U-Net pretrained on the PolNet simulations of the challenge, and the winning ensemble.

The first two stages used only simulations: 54 Tetris volumes of the six species among 100 distractors, with the on-the-fly acquisition simulation. The test tomograms are only available in denoised form, and our simulator has no option to imitate denoising. We approximated their cleaner, higher-contrast appearance by leaving out the ice background and by sampling larger phase shifts than for conventional defocus data, which strengthens the low-frequency contrast of the particles. In preliminary runs with small spheres, the VLP class was learned late or not at all, depending on the run. The first stage was therefore made easier. The spheres had a radius of 6 voxels for five species and of 12 voxels for the VLPs; the training patches of 40^3^ voxels were sampled with a random shift of at most 5 voxels around the particles, instead of 13 by default, so that the small patch stayed close to the particle it was drawn for; and the phase shift was sampled from 40–90°. After 150 epochs, the three replicates scored 0.342–0.425 on the private test set. The best of them on the public test set was then trained for another 170 epochs on a harder task, with spheres of radius 4 voxels for all species, the default random shift and a phase shift sampled from 20–60°, which raised the private scores of the three new replicates to 0.470–0.498, still without any experimental tomogram or annotation, and despite the simulations only approximating the denoised data.

The last two stages used the seven training tomograms of the challenge, with the simulation switched off and six tomograms for training and one for validation in each replicate. For the transfer to experimental data, the three replicates started from the best second-stage model on the public test set, only the last two layers were trained, and the patch size was increased to 64^3^ voxels; after 120 epochs, they scored 0.527–0.544. Visual inspection of their false positives on the training tomograms revealed clearly visible particles that were missing from the annotations, and we added them to reduce the label noise. For the final fine-tuning, all layers were trained on the extended annotations with a learning rate ten times lower, starting from the transfer model with the best validation curves. After 110 epochs, the three fine-tuned replicates reached private scores of 0.720– 0.722 (public scores 0.724–0.730). In every stage, the epoch was chosen from the training curves by submitting several epochs around the point where the model had stabilized and comparing their Kaggle scores.

Each stage improved the score (Table 3). The harder simulation stage alone raised the private score by 0.04 to 0.07, and the final fine-tuning by 0.19 over its parent transfer model. After fine-tuning, the single network scored above the DeepFinder baseline of the organizers, trained from scratch on the same seven tomograms (0.567; [17]), above DeepETPicker (0.676), the best in-field picker benchmarked by the organizers, and in line with the U-Net of the organizers pretrained on the PolNet simulations distributed with the challenge (0.71 with expanded data augmentation [17]). It remained below the winning entries (0.777–0.788 for the top ten) but above the 250th-ranked one (0.703, read from the Kaggle leaderboard of the competition).

## Discussion & Conclusions

### 1. Simulation-only models transfer to experimental data

Trained only on simulated data, the VPP models picked ribosomes in EMPIAR-10988 with a median per-tomogram F1 of 0.77 after masking and size cutoff (Fig. 3a, Table 1), close to the 0.79 of DeePiCt [14], which was trained on eight annotated tomograms of the same dataset and tested on the remaining two. This result was obtained with a single model that also picks FAS, and with a simulation much simpler than in the first version of Template Learning [9]. There, every specimen was modeled atom by atom, and its complete tilt series was simulated and reconstructed before training. Here, the specimen is assembled from low-resolution density volumes of the molecules, and a simplified image formation model is applied directly to each training patch, in place of the multislice simulation of tilt series with Parakeet [33]. The ribosome scores are only somewhat below those of the dedicated ribosome models of the first version. Most of this performance does not depend on the annotations: the cytosol mask alone gave a median F1 of 0.70, whereas the size cutoff was set from the annotations, so that the results with the cutoff are an optimistic estimate of what a user without annotations would obtain.

Without the phase plate, the DEF models reached a median per-tomogram ribosome F1 of 0.67 with mask and cutoff, and 0.59 with the mask alone (Supplementary Table S6). This is lower than in the VPP tomograms, as expected from the lower contrast, but the three models behaved similarly (median F1 0.68, 0.62 and 0.68) and performance was homogeneous across tomograms. It is also above what the VPP-trained DeePiCt models reached on the DEF tomograms after spectrum equalization (0.59; [14]). In contrast, our models were trained without using any annotated tomogram or pre-processing: the same simulated volumes served for both acquisition modes, and switching the phase plate off in the simulator was enough to adapt the model.

FAS remains the harder target, as in all previous studies of this dataset. Its shell-like structure gives a less dense signature and a lower SNR than the ribosome, template matching failed to detect it when the annotations were built [14], and it is 35 to 70 times rarer than the ribosome in these tomograms. Trained only on simulations, the VPP models reached a median per-tomogram F1 of 0.26 with mask and cutoff (Fig. 3b, Table 1). This is below DeePiCt (0.46) but above a supervised multi-class DeepFinder trained on the annotations (0.11), while single-class DeepFinder models failed to localize FAS [14]. It is also higher than with the first version of Template Learning [9], now with the same filled-silhouette targets as the ribosome. FAS depended much more on the cytosol mask than the ribosome: the mask removed 79% of the FAS predictions and almost quadrupled the median F1, consistent with the strong effect of masking on FAS reported for DeePiCt [14]. In the DEF tomograms, the models were very conservative for FAS and reached a median per-tomogram F1 of 0.15 (Fig. 3b, Table 1), the same as the VPP-trained DeePiCt models applied to these tomograms [14]. In both acquisition modes, the limiting factor was recall.

Interestingly, the atomic models of FAS available in the PDB and obtained from in vitro data apparently differ from its in situ structure. The subtomogram average of *S. pombe* FAS shows prominent densities protruding from the equator of the barrel, which could not be assigned on the basis of published structures [14]. Since no atomic model with these densities exists, our FAS templates do not exactly match the complex in the tomograms, and a more accurate template could improve FAS recall.

It should be noted that the evaluation of particle picking, in this case mainly the F1 scores, is limited by the accuracy of the ground-truth annotations. The ground truth of EMPIAR-10988 was built iteratively from template matching, DeePiCt predictions and manual picking, and in the DEF tomograms part of the ribosome annotations came from models trained on the VPP data [14]. On visual inspection (Fig. 2; Supplementary Fig. S6), some predictions counted as false positives are visible but unannotated particles, some annotations do not correspond to a visible particle, and some particles are annotated both as a ribosome and as FAS. Some ribosomes, mostly in the DEF tomograms, are also annotated twice, with two coordinates a short distance apart on the same particle: 22 pairs of ribosome annotations lie within 5 voxels of each other in the DEF tomograms, against none in the VPP tomograms, whereas 62 of the 731 FAS annotations of the VPP tomograms lie within 5 voxels of a ribosome annotation (Supplementary Fig. S6). Correct picks of unannotated particles lower the measured precision, and wrong or duplicated annotations lower the measured recall, since a single pick can match only one of the two annotations of a particle, so that the DEF scores are probably underestimated. Roughly half as many FAS were annotated in the DEF tomograms as in the VPP tomograms, which the authors attributed to the lower SNR [14].

### 2. Few annotated tomograms suffice for fine-tuning

Fine-tuning on experimental annotations improved ribosome picking further, and few annotations were needed. Fine-tuned on two annotated tomograms (VPP 2/10 models), the pretrained network reached a median per-tomogram F1 of 0.85, above DeePiCt [14] (0.79) trained from scratch on eight tomograms, and close to the VPP 8/10 models (0.86; Fig. 3a, Table 1). The largest gain was before post-processing, where the median F1 rose from 0.57 to 0.79, so that the fine-tuned models depend much less on the mask and the cutoff. The pretrained network has already learned what the ribosome looks like from the simulations, and fine-tuning with the annotations only helped to adapt it to the experimental data, which took about 3.5 h on one GPU.

Fine-tuning improved FAS more than the ribosome, but needed more annotated particles. In the VPP 2/10 models, whose single training tomogram contained only 40 to 101 FAS, it mainly removed false positives and raised the median F1 with mask and cutoff from 0.26 to 0.36, more than three times that of the supervised multi-class DeepFinder [13] (Table 1). In the VPP 8/10 models, with about 500 FAS for training, the recall before the cutoff rose from 0.46 (VPP 2/10) to 0.64, and the median F1 reached 0.54, above DeePiCt trained on the same number of annotated tomograms, although this value rests on only six per-tomogram scores. For comparison, RobPicker, a supervised framework built for noisy labels and rare classes, reports mean F1 scores of 0.80 for ribosomes and 0.41 for FAS on these VPP tomograms when trained on eight of them (five-fold cross-validation; [18]); its metric and splits differ from ours, so the comparison is indicative only. How many tomograms need to be annotated thus depends on the particle and on how many examples each tomogram contains: one or two are enough for an abundant particle such as the ribosome, and more are worth annotating only for rare or low-contrast particles.

In the DEF tomograms, fine-tuning also led to a larger relative improvement in FAS picking than in ribosome picking. The DEF 2/10 models reached a median ribosome F1 of 0.80, against 0.67 before fine-tuning and 0.59 for DeePiCt trained on the VPP tomograms (Table 1), and the DEF 8/10 models added little (0.82). For FAS, the DEF 2/10 models raised the median F1 from 0.15 to 0.27, but the DEF 8/10 models did not improve it further, unlike the VPP 8/10 models. The DEF tomograms contain about half as many annotated FAS, so that the DEF 8/10 models saw only 235 to 286 FAS during training, half as many as their VPP counterparts, and were each tested on 34 to 113, too few for a precise estimate. This is consistent with the conclusion above: for a rare particle, the number of annotated examples, rather than the number of annotated tomograms, determines how much fine-tuning helps.

### 3. Varying crowding and abundance makes picking more exhaustive

Varying crowding and target abundance in the simulated samples made the nucleosome models more exhaustive: they recovered nearly 90% of the expert annotations on purified chromosomes and more than 60% *in situ*, while detecting many more particles than the expert had annotated. This gain did not come from more training examples, since the fixed training set contained 1.7 times as many nucleosomes as the varied training set, but from the variety of their surroundings. In the fixed set, every nucleosome was packed at the same spacing and in the same proportion of neighboring molecules, whereas chromatin presents nucleosomes in a wide range of packing, from isolated particles to densely packed clusters. A model that has only seen one packing density likely learns to rely on it and misses nucleosomes whose surroundings differ. The varied set spanned this range, from sparse volumes with 5% nucleosomes and wide spacing to volumes in which nucleosomes made up 90% of the particles and were packed almost in contact. The benefit was largest for the *in situ* data, where the nucleosomes are surrounded by other nuclear complexes and the tomogram also contains nucleoplasm, nucleolus and cytoplasm, that is, where the context differs most from that of a single fixed simulation. Both variations are part of the self-configuring simulator and require no input from the user. This increased exhaustiveness came with a trade-off, as the varied models made more picks and probably also picked more non-nucleosome particles. Depending on the biological question, one may therefore prefer more selective picking or more exhaustive detection; in the latter case, additional false positives can be removed through downstream filtering or post-processing. The nucleosome datasets are only partially annotated, so that only the recovery of expert annotations could be measured, and a model that picks more will in general recover more of them.

### 4. A curriculum from simulations exposes missing annotations and lifts a simple network above the in-field baselines

On the CZII challenge, a single DeepFinder network of about 0.9 million parameters that we trained on our synthetic data, without ensembling, model soup or larger backbone, reached a private score of 0.721 after pretraining on simulations and fine-tuning on the seven training tomograms. This is above the in-field pickers benchmarked by the organizers, DeepFinder (0.567) and DeepETPicker (0.676), and in line with the best results of the sensitivity analysis that the organizers ran on their own U-Net (0.71 to 0.73) [17]. The winning entries scored higher, 0.777 to 0.788 for the top ten, but they combined several larger networks, often with pretrained encoders [17]. These components are independent of the training data and could be combined with pretraining on Template Learning simulations. The same holds for methods that act on the training procedure, such as RobPicker [18], which has also been evaluated on this benchmark: it corrects label noise automatically during training, where we extended the annotations by hand.

We implemented two strategies that improved model training. The first was the curriculum [45]. Large targets, patches drawn close to the particles and larger phase shifts made the first stage learn all six species, including the VLPs, which were otherwise learned late or not at all; the harder second stage then improved the score without any experimental data. The transfer to experimental data followed the same principle, first training only the last two layers, then all layers at a lower learning rate. The second strategy concerned label noise. The challenge ground truth was curated to be clean rather than complete [16,17], so that a model trained on it is taught that some genuine particles are background. The transferred model, which had learned the six species from simulations with exact labels, pointed to particles missing from the annotations, consistent with the observation of the organizers that many contestants’ models outperformed the annotation process [17]. The final stage, which combined the extended annotations with the training of all layers, gave the largest gain of the curriculum; the two changes were introduced together, so their contributions cannot be separated here.

The CZII scores are also limited by the data: the test tomograms are only available in denoised form, which changes their appearance compared with the raw tomograms used elsewhere and which our simulator imitates only roughly, by leaving out the ice background and increasing the phase shift. Models trained only on these simulations nevertheless reached private scores of up to 0.50. In addition, correct picks of particles missing from the curated annotations are counted as false positives, although the F4 score limits this penalty.

### 5. Simple simulations suffice for pretraining

Our simulation approach is deliberately simple: the specimen is assembled from low-resolution density volumes rather than modeled atom by atom, and the image formation is a filter applied to each training patch rather than a reconstructed simulated tilt series. The simulations are designed for training rather than for realism, and yet they were sufficient to train pickers that transfer to experimental data. On the CZII challenge, pretraining the U-Net of the organizers, a network of similar size to ours (1.1 million parameters), on the PolNet simulations distributed with the challenge, which were built to resemble the phantom sample, improved its score by only 0.01 to 0.03 [17], whereas our simulation-only model scored close to 0.50 on the private test set without any experimental data, and the model fine-tuned from it scored in line with their pretrained U-Net (0.721 against 0.71). Because the networks, training schedules, augmentations and annotations differ, this comparison does not show that one simulation is better than the other, but it suggests that realistic, expert-configured simulations are not required for useful pretraining. This matters for users: TL2 needs only the atomic models of the targets, and every other setting of the specimen assembly is derived by self-configuring rules, so that a picker can be pretrained with little expertise in simulation and on a single GPU.

### 6. Conclusion

Here, we present TL2, a framework for training particle-picking networks using structured domain randomization. Starting from the atomic models of the targets alone, it lets non-expert users pretrain a picker. We show that such pickers worked directly on experimental tomograms for an abundant, high-contrast complex, the ribosome (median F1 of 0.77 with a phase plate, close to supervised networks trained on annotations of the same dataset, and 0.67 without). They fell short for the rare, hollow FAS (0.26 and 0.15) and missed more than a third of the expert nucleosome annotations in the cell nucleus; in such cases, they can be fine-tuned on a few annotated tomograms. To build the training data, Tetris assembles the target molecules, their conformational variants from normal mode analysis and a hundred distractors at crowding levels and abundances that change from one volume to the next, and the simplified acquisition simulator turns every training patch into a different tomogram. Since a new set of acquisition parameters is sampled for each patch, a model never sees the same conditions twice: the number of distinct simulated patches is the batch size times the number of steps per epoch times the number of epochs, that is, 2,500 per epoch and 125,000 to 250,000 in total for the simulation-only EMPIAR-10988 models (50 or 100 epochs). The simulator is built for this diversity rather than for the realism of any single simulation, which keeps it simple and fast.

Our data simulation framework is data-centric rather than being tied to over-tuned network architectures. Here, we used it to train DeepFinder, and we envision that the simulated volumes and segmentation targets it produces can be used to train other pickers, such as DeePiCt [14], DeepETPicker [15], or the larger network architectures used by the challenge winners. Both the on-the-fly simulation of imaging conditions and the progressive training strategy used for the CZII challenge (Results, section 4) can be combined with these networks. Although we tested only DeepFinder, TL2 can thus in principle serve as a source of pretraining data for the network of the user’s choice. Overall, TL2 provides a flexible and accessible foundation for developing and pretraining particle-picking methods in cryo-ET, reducing reliance on manually annotated data and paving the way towards more data-efficient and increasingly automated particle picking across a wider range of datasets.

## Software and computing resources

Early access to TL2 software is available from the corresponding authors upon reasonable request.

All computations reported here were run on NVIDIA RTX A6000 GPUs (48 GB). Generating one Tetris volume of 4096 × 4096 × 1024 Å (256 × 256 × 64 voxels at 16 Å) takes about 5 min on average on a single NVIDIA RTX A6000 GPU, depending on crowding and target abundance; with four GPUs in parallel, the 120 volumes of the EMPIAR-10988 training set were generated in about 2.5 h. All networks were trained on a single GPU; the time per epoch and the total training time of each experiment are given in Supplementary Notes S2–S4.

## Data and code availability

The following datasets used in this study are available on EMPIAR under insertion codes EMPIAR-10988 (S. pombe tomograms annotated for ribosomes and FAS), EMPIAR-11969 (purified Gallus gallus mitotic chromosomes) and EMPIAR-10679 (subtomograms of the manually annotated nucleosomes from the in situ tomogram of a Drosophila melanogaster embryonic brain cell nucleus). The phantom dataset of the CZII challenge is available on the CryoET Data Portal under accession codes DS-10440, DS-10445 and DS-10446.

The TL2 code is under preparation for public release, and early access is available upon request from the corresponding authors.

## Acknowledgements

We thank all members of the Image Analysis Hub (IAH) at Institut Pasteur for their support, Rémi Vuillemot for helping with normal mode analysis, and Mounir Messaoudi and Charles Kervrann for discussions on deep learning. MH and JYT were supported by Institut Pasteur and the Agence Nationale de la Recherche (ANR-24-INBS-0005). IT was supported by a PhD fellowship awarded by the Interdisciplinary Thematic Institute IMCBio, as part of the ITI 2021–2028 program of the University of Strasbourg, CNRS, and Inserm, with funding from IdEx Unistra (ANR-10-IDEX-0002), the SFRI-STRAT’US project (ANR-20-SFRI-0012), and EUR IMCBio (ANR-17-EURE-0023) within the framework of the French Investments for the Future Program. ME was supported by the French National Research Agency (ANR-23-CE45-0012-01).

## Author contributions

IT, ME and MH designed the method. IT and MH implemented the method software. IT annotated the nucleosomes in the tomogram of purified mitotic chromosomes and MH extended the annotations of the CZII training tomograms. IT, ME and MH designed the benchmarking experiments. IT performed the benchmarking experiments under the supervision of ME and MH. IT, JYT, ME and MH interpreted the results. JYT and ME acquired funding and handled project administration. IT wrote the first draft of the manuscript that was refined by ME and MH. All authors reviewed and approved the final version of the manuscript.

## Declaration of generative AI and AI-assisted technologies

During the preparation of this work, the authors used Claude to assist with programming tasks, writing and design of Figure 1 and supplementary Figure 1. The authors reviewed and edited the content as needed and take full responsibility for the content of the publication.

