## Supplementary materials for "Template Learning 2: structured domain randomization and on-the-fly simulation for particle picking in cryo-electron tomography"

#### Overview of the Supplementary Notes

The Supplementary Material is organized into five notes, each with its tables and figures. Supplementary Note S1 describes the EDT-based placement of molecules in Tetris assembly (Supplementary Fig. S1). Supplementary Notes S2–S4 detail the three sets of experiments: the training set, training, evaluation and fine-tuning for EMPIAR-10988 (Supplementary Table S1); the two training sets, training and evaluation for the nucleosomes (Supplementary Tables S2 and S3); and the scoring, simulated training set, training curriculum, extended annotations and epoch selection for the CZII challenge (Supplementary Table S4). Supplementary Note S5 reports the detailed EMPIAR-10988 results of the simulation-only and fine-tuned models on the VPP and DEF tomograms, together with examples of annotation issues (Supplementary Tables S5–S8 and Supplementary Figs S2–S6). Section, table and figure numbers without the prefix S refer to the main text.

### Supplementary Note S1. EDT-based placement in Tetris assembly

The EDT-based placement of molecules during Tetris assembly, described in the main text (Methods, section 2), is illustrated in Supplementary Fig. S1.

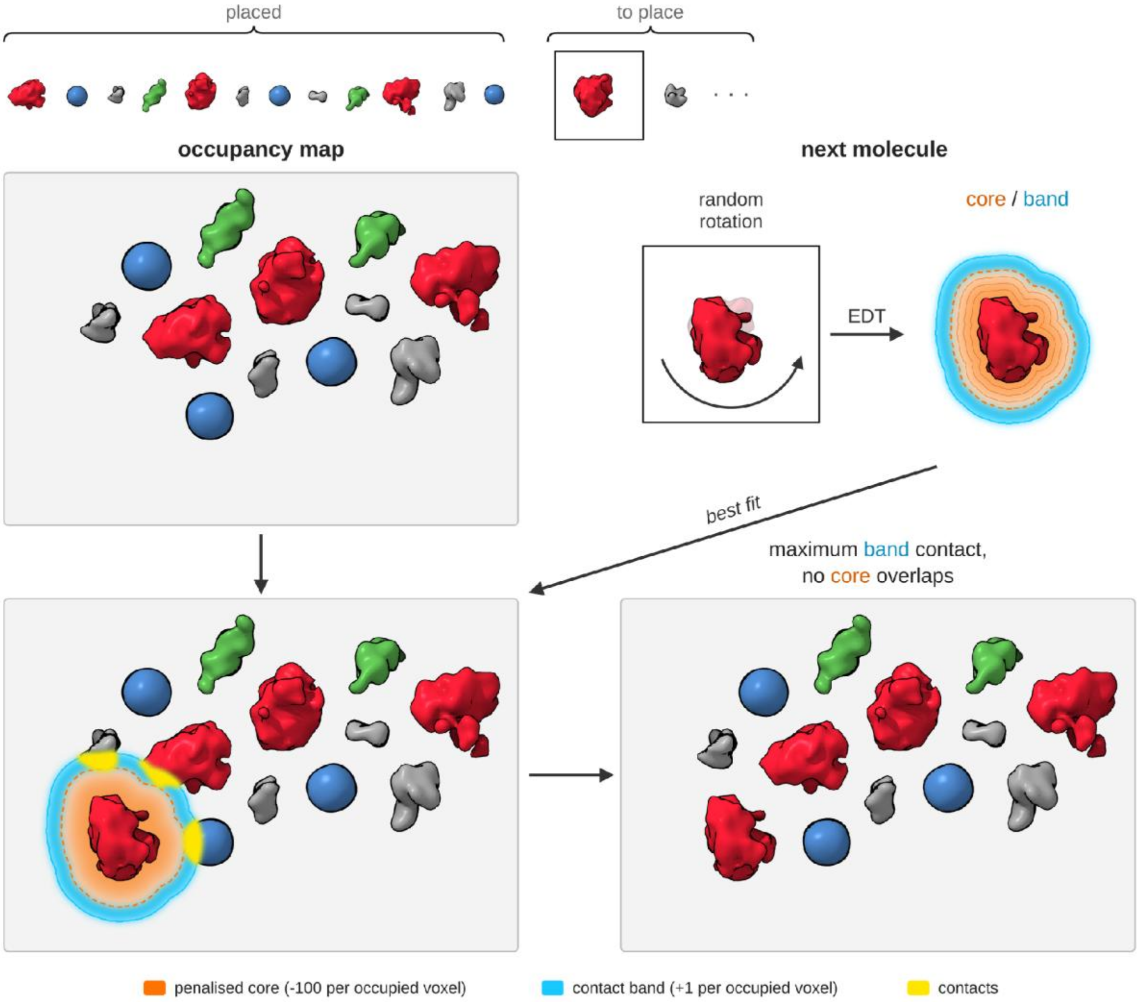


**Supplementary Fig. S1. EDT-based placement in Tetris assembly.** Molecules are placed one at a time in queue order (top; ribosomes red, apoferritins blue, thyroglobulins green, distractors gray), and every placed molecule is written into an occupancy map. The next molecule in the queue, here a ribosome, is first randomly rotated. The EDT of its surface then defines two shells. In this example the insertion distances are [5, 6] at 16 Å per pixel. The first 5 voxels from the surface (< 80 Å) form a penalized core (orange, −100 per occupied voxel). The single voxel beyond it (80–96 Å) forms a favored contact band (cyan, +1 per occupied voxel). This template is cross-correlated with the occupancy map (via FFT), and the molecule is placed where band contacts with neighbors (yellow) are greatest and the core overlaps nothing (bottom left). The occupancy map is then updated (bottom right) and the next molecule in the queue is placed in the same way. Molecules are shown as top-down views of their 3D volumes; distances are exaggerated for clarity.

### Supplementary Note S2. EMPIAR-10988 experiments

*Training set.* A single training set containing both complexes was generated with the self-configuring simulator (Supplementary Table S1). The ribosome category contained six atomic models and the FAS category two. Linear NMA added 70 deformed ribosome models (11–12 per structure) and 70 deformed FAS models (35 per structure), for a total of 76 ribosome and 72 FAS templates. These were packed with 100 distractors into 120 Tetris volumes of 4096 × 4096 × 1024 Å, in which crowding and the target abundance of each category were varied as described in the main text (Methods, section 2). All eight crowding and all eight abundance levels were used, but the 120 volumes covered 120 of the 128 combinations of crowding level, abundance level and category: the widest spacing (10–11 voxels) was combined only with abundances of 5–50%. The number of copies of a category per volume varied widely, from 0.3 to 64% of all particles of a volume for ribosomes and from 0.2 to 65% for FAS. The densities were regenerated at 13 Å/pixel, and the segmentation targets were the filled silhouettes of the molecules. No experimental tomogram, annotation or physics-based pre-simulation was used: all imaging effects were introduced on the fly during training.

*Simulation-only training.* DeepFinder was trained from scratch on 119 of these clean volumes, the last one being kept for validation. Every patch was passed through the on-the-fly acquisition simulator with parameters drawn independently from wide ranges (Supplementary Table S1), followed by the conventional augmentations. Two models were trained that differ in a single setting: the phase plate was switched on in the simulator for the VPP model and off for the DEF model. One epoch took about 8–11 min on a single NVIDIA RTX A6000 GPU, including the simulation of the 2,500 patches it contains. Each model was trained three times independently with identical settings. The epoch used for inference (Supplementary Table S1) was selected approximately from the learning curves, and neighboring epochs were tested as well. Generating the 120 simulated volumes took about 2.5 h on four GPUs in parallel, and training a model took 8 h (VPP, 50 epochs) to 15 h (DEF, 100 epochs).

*Evaluation.* Each model was applied to the ten tomograms of the corresponding acquisition mode with test-time augmentation, and particles were extracted from the segmentation maps by connected component analysis, without any size filtering at this stage. A prediction was counted as a true positive (TP) when it lay within 10 voxels of an annotated particle of the same class, each annotation being matched to at most one prediction (maximum one-to-one matching per tomogram). Unmatched predictions are false positives (FP) and unmatched annotations false negatives (FN). Two post-processing steps were assessed separately and in combination. First, masking: predictions outside the cytosol masks provided with the dataset were discarded. Because 99.9% (VPP) and 99.8% (DEF) of the annotated ribosomes and 99.9% and 99.2% of the annotated FAS lie inside these masks, the masks were applied to the predictions only. Second, thresholding: connected components smaller than a minimum size were discarded, with the cutoff set where the precision and recall curves, pooled over the ten tomograms, intersect. The cutoff was determined separately for each model, class and mask condition; when the two curves did not intersect, the cutoff maximizing the pooled F1 score was used instead. For each model, we report precision (P), recall (R) and F1 pooled over the ten tomograms, and the F1 score of every tomogram. The per-tomogram F1 scores of the three models were pooled ($n = 3 \times 10 = 30$) and summarized by their median and range, while pooled P, R and F1 are given as mean ± s.d. over the three models.

*Fine-tuning of the VPP model.* To test how many annotated tomograms are needed, the first VPP model (Supplementary Table S5) was fine-tuned in two settings, each repeated three times. In the first, it was fine-tuned on only two annotated tomograms, one used for training and the other for validation, and tested on the remaining eight, with three different pairs (TS_0010/TS_0007, TS_0001/TS_0009 and TS_0007/TS_0006, training/validation). These training tomograms contained between 617 and 3,373 annotated ribosomes and between 40 and 101 annotated FAS. In the second, it was fine-tuned on eight annotated tomograms, seven for training and one for validation, and tested on the remaining two (TS_0003/TS_0010, TS_0005/TS_0009 and TS_0003/TS_0007, with validation on TS_0001, TS_0008 and TS_0004). The seven training tomograms contained between 15,514 and 19,298 annotated ribosomes and between 505 and 534 annotated FAS. In both settings, the on-the-fly simulation was switched off, the conventional augmentations were kept, all layers remained trainable and the learning rate was lowered to $10^{-5}$. One epoch took about 2.4 min (two tomograms) or 2.6 min (eight tomograms) on a single NVIDIA RTX A6000 GPU. Epoch 90 was used for all six models: the validation loss of the first two-tomogram model was lowest at this epoch, and for the first eight-tomogram model, the F1 with mask and cutoff on its test tomograms changed little between epochs 20 and 100 (0.84–0.87 for ribosomes and 0.53–0.55 for FAS) and was highest at epoch 90 for both classes. Inference, matching and post-processing were the same as for the simulation-only models.

*Fine-tuning of the DEF model.* The first DEF model (Supplementary Table S6) was fine-tuned in the same two settings, with the same parameters. On two tomograms, the three pairs were TS_041/TS_037, TS_028/TS_026 and TS_026/TS_034 (training/validation); the training tomogram contained between 838 and 5,305 annotated ribosomes and between 16 and 76 annotated FAS. On eight tomograms, the test tomograms were TS_026/TS_041, TS_026/TS_029 and TS_028/TS_034, with validation on TS_028, TS_037 and TS_041; the seven training tomograms contained between 14,000 and 20,520 annotated ribosomes and between 235 and 286 annotated FAS, about half as many FAS as in the VPP setting. One epoch took about 2.5 min on a single NVIDIA RTX A6000 GPU in both settings. The epoch was chosen on the validation loss of the first model of each setting, averaged over each epoch and compared at the saved epochs (every 10 epochs): epoch 40 for the two-tomogram models (about 1.7 h of training) and epoch 90 for the eight-tomogram models (about 3.7 h), used for all three models of each setting. The F1 with mask and cutoff of these first models changed little over the neighboring saved epochs (two tomograms, epochs 30–60: 0.80–0.81 for ribosomes and 0.22–0.27 for FAS; eight tomograms, epochs 60–100: 0.79–0.80 and 0.24–0.27).

**Supplementary Table S1. Simulation, training and inference settings of the ribosome + FAS models (EMPIAR-10988).** The same Tetris volumes were used for the VPP and DEF models; the two models differ only in the phase plate setting of the on-the-fly simulator. Ranges are sampled uniformly and independently for every training patch.

| Parameter | Value |
| --- | --- |
| **Simulated sample (Tetris)** | |
| Ribosome templates | 6 PDB models (4UG0, 4V6X, 6Y0G, 6Y2L, 6Z6M, 7CPU) + 70 NMA variants = 76 |
| FAS templates | 2 PDB models (4V59, 6QL5) + 70 NMA variants (35 per structure) = 72 |
| NMA | linear, 20 modes, cutoff 15 Å, deformation range 600 |
| Distractors | 100 PDB structures (~30 kDa – ~2 MDa) |

| Parameter | Value |
| --- | --- |
| Volume size | 4096 × 4096 × 1024 Å (packing at 16 Å/pixel, 32 Å resolution) |
| Crowding (insertion distances, voxels at 16 Å) | [1,2], [2,3], [3,4], [4,5], [6,7], [7,8], [8,9], [10,11] |
| Target abundance per category | 5, 20, 35, 50, 60, 70, 80, 90% |
| Number of volumes | 120 (119 training, 1 validation) |
| Output voxel size / volume size | 13 Å / 315 × 315 × 79 voxels |
| **On-the-fly acquisition simulation (per patch)** | |
| Ice background (Gaussian random field density) | 0.75–1.2 |
| Maximum tilt angle / tilt step | ±30° to ±60° / 1, 2 or 3° |
| Total dose | 120–160 $e^-/Å^2$ |
| Defocus / per-tilt defocus variation | −2 to −6 µm / 0.1–0.5 µm |
| Voltage / Cs / amplitude contrast | 200 or 300 kV / 2.2–2.7 mm / 0.05–0.15 |
| Dose-dependent B-factor | 0–0.01 |
| Phase shift | VPP model: phase plate on, 60–90°; DEF model: phase plate off, 0–20° |
| Noise (Poisson scale / Gaussian s.d.) | 0.5–1.5 / 0.75–2.0 |
| Conventional augmentations | on (90° rotations, flips, small rotations, intensity) |
| **Training** | |
| Network / classes | DeepFinder U-Net / background, FAS, ribosome |
| Patch size / batch size / iterations per epoch | $48^3$ voxels / 25 / 100 |
| Learning rate | $10^{-4}$ |
| Epochs trained (epoch used) | DEF: 150, 150, 150 (100); VPP: 500, 100, 100 (50) |
| Time per epoch | ~8–11 min on one NVIDIA RTX A6000 |
| **Inference** | |
| Segmentation / clustering | test-time augmentation / connected components, radius 8 voxels |
| Matching | one-to-one, 10 voxels (~135 Å) |

### Supplementary Note S3. Nucleosome experiments

***Training sets.*** To test whether varying crowding and target abundance improves particle picking, we generated two nucleosome training sets that differ only in these two settings (Supplementary Table S2). Both were built from the same nine nucleosome structures and their 70 NMA variants, packed with 100 distractors into 60 Tetris volumes of 4096 × 4096 × 1024 Å and regenerated at 8 Å/pixel. In the varied set, the insertion distances cycled through eight crowding levels, from 1–2 to 10–11 voxels at 16 Å, and the nucleosome abundance through eight levels, from 5 to 90% of the particles scheduled per iteration (all levels were used, but the 60 volumes covered 60 of the 64 combinations: the widest spacing was combined only with abundances of 5–50%); the number of nucleosomes per volume therefore ranged from 32 to 5,013. In the fixed set, all volumes were packed with a single insertion distance (2–3 voxels) and a 50% abundance, giving 1,921 to 2,021 nucleosomes per volume. The fixed set thus contained more nucleosomes in total (118,274 against 71,174), but always in the same packing.

***Training and evaluation.*** Three DeepFinder models were trained on each set with the same on-the-fly simulation and training settings (Supplementary Table S3), and the weights of epoch 50 were used for all six models. One epoch took about 4–5 min on a single NVIDIA RTX A6000 GPU, including the on-the-fly simulation, and training a model to epoch 50 took about 4 h. The models were applied to the two partially annotated tomograms described in the main text (Results, section 1.1). Since the annotations are partial, precision cannot be computed, and the fraction of expert annotations recovered by each model is reported. A pick and an expert annotation were considered the same if they were within 53 Å of each other, a value derived from the 110 Å diameter of the nucleosome, with one-to-one matching. Picks from small clusters were removed, to keep the number of picks low while recovering most of the expert annotations, with one cluster-size cutoff per tomogram shared by the six models: 590 voxels on the chicken chromosomes and 340 voxels *in situ*.

**Supplementary Table S2. Synthetic data with varied or fixed crowding and target abundance (nucleosome models, Table 2 of the main text).** The two sets differ only in these two settings; with varied settings, the volumes cycle through the combinations of the crowding and abundance levels (60 of the 64 combinations; the widest spacing only with abundances of 5–50%).

| Parameter | Value |
| --- | --- |
| **Simulated sample (Tetris)** | |
| Nucleosome templates | 9 PDB models (2PYO, 4QLC, 5WCU, 7DBP, 7KBE, 7KBF, 7PEY, 7XZY, 7Y00) + 70 NMA variants = 79 |
| NMA | non-linear (RTB), 20 modes, cutoff 15 Å, deformation range 290, 70 deformations in total (7–8 per template) |
| Distractors | 100 PDB structures (~30 kDa – ~2 MDa) |
| Volume size | 4096 × 4096 × 1024 Å (packing at 16 Å/pixel, 32 Å resolution) |
| Crowding, varied / fixed (insertion distances, voxels at 16 Å) | [1,2], [2,3], [3,4], [4,5], [6,7], [7,8], [8,9], [10,11] / [2,3] |
| Target abundance, varied / fixed | 5, 20, 35, 50, 60, 70, 80, 90% / 50% |
| Tetris iterations (maximum) / grind mode | 100 / off |
| Number of volumes | 60 (59 training, 1 validation) |
| Output voxel size / volume size | 8 Å / 512 × 512 × 128 voxels |

**Supplementary Table S3. On-the-fly simulation, training and inference settings, identical for the six nucleosome models** (three trained on each dataset of Supplementary Table S2). Ranges are sampled uniformly and independently for every training patch.

| Parameter | Value |
| --- | --- |
| **On-the-fly acquisition simulation (per patch)** | |
| Ice background (Gaussian random field density) | 0.75–1.2 |
| Maximum tilt angle / tilt step | ±30° to ±60° / 1, 2 or 3° |
| Total dose | 120–160 $e^-/Å^2$ |
| Defocus / per-tilt defocus variation | −2 to −4 µm / 0.1–0.5 µm |
| Voltage / Cs / amplitude contrast | 200 or 300 kV / 2.2–2.7 mm / 0.05–0.15 |
| Dose-dependent B-factor | 0–0.01 |
| Phase shift | phase plate off, 0–20° |
| Noise (Poisson scale / Gaussian s.d.) | 0.5–1.5 / 0.75–2.0 |
| Conventional augmentations | on (90° rotations, flips, small rotations, intensity) |
| **Training** | |
| Network / classes | DeepFinder U-Net / background, nucleosome |
| Patch size / batch size | $40^3$ voxels / 25 |
| Learning rate | $10^{-4}$ |
| Epoch used | 50 |
| Time per epoch | ~4–5 min on one NVIDIA RTX A6000 |
| Replicates | 3 per training set |
| **Inference** | |
| Segmentation / clustering | test-time augmentation, patch $96^3$ voxels / connected components, radius 5 voxels |
| Matching to expert annotations | one-to-one, 53 Å (6.4 voxels at 8.3 Å; 6.0 voxels at 8.8 Å) |
| Cluster-size cutoff (picks kept) | ≥ 590 voxels (chicken chromosomes), ≥ 340 voxels (*in situ*) |

### Supplementary Note S4. CZII challenge experiments

***Scoring**.* Predictions are computed within the Kaggle environment and scored by the platform. The ground truth was curated to be as clean as possible rather than as complete as possible: the rounds of classification that removed false positives also discarded some genuine particles. Recognizing that the annotations are not exhaustive, the organizers scored submissions with the F4 score, which weights recall far more than precision and is therefore lenient toward picks of unannotated particles. A pick counts as a true positive if it lies within half the particle radius of an annotation (from 30 Å for apoferritin to 75 Å for ribosomes), and the final score is a weighted average over five particle classes, with a weight of 1 for ribosomes, apoferritin and virus-like particles and 2 for the more difficult thyroglobulin and β-galactosidase; β-amylase was not scored (Peck et al. 2026). Our models were applied to the 485 denoised tomograms of the public and private test sets, for the five scored particle classes.

***Simulated training set**.* The simulated training set consisted of 54 volumes containing the six species of the phantom sample, apoferritin, β-amylase, β-galactosidase, ribosome, thyroglobulin and virus-like particles (VLPs), among 100 distractors (Supplementary Table S4). β-Amylase, which is tetrameric in the sample, was represented by monomeric templates (52 kDa); as this class is not scored in the challenge, it does not enter the scores reported here. Each species was in turn the emphasized category, at three abundances (5, 50 and 90%) and three crowding levels, and the volumes were regenerated at the 10 Å/pixel of the challenge tomograms. Because the challenge annotations are particle centers without orientations, all training targets, simulated and experimental, were spheres rather than filled silhouettes. Of the 54 volumes, 53 were used for training and one for validation.

***Curriculum**.* The model was trained in four stages of increasing difficulty, each starting from the weights of one model of the previous stage (main text Table 3, Supplementary Table S4). Each stage was run three times with identical settings (in stages 3 and 4, with a different validation tomogram for each replicate), and the next stage started from replicate 2. The epoch counter restarted at every stage, so that the final model was trained for 320 epochs on simulations and 230 on experimental data, about 60 h on one NVIDIA RTX A6000 GPU in total.

***Stage 1**: simulations, easier task.* In preliminary runs with small spheres, the VLP class was learned late or not at all, depending on the run. The first stage was therefore trained from scratch with spheres of 6 voxels for apoferritin, β-amylase, β-galactosidase, ribosome and thyroglobulin and of 12 voxels for the VLPs. Patches of $40^3$ voxels were sampled around the particles with a random shift of at most 5 voxels, instead of the default 13, so that the small patch stayed close to the particle it was drawn for. The phase shift was sampled from 40–90°. Epoch 150 (about 12 h) was used; the three replicates scored 0.342, 0.425 and 0.361 on the private test set.

***Stage 2**: simulations, harder task.* Starting from epoch 150 of replicate 2 of stage 1, the best on the public test set, the three replicates were trained on the same volumes with spheres of 4 voxels for all species, the default random shift of 13 voxels and a phase shift sampled from 20–60°, all other settings unchanged. Epoch 170 (about 14 h) was used; the private scores were 0.470, 0.498 and 0.470.

***Stage 3**: transfer to the experimental data.* Starting from epoch 170 of replicate 2 of stage 2, the best on the public test set, the three replicates were trained on the seven training tomograms of the challenge, each with six tomograms for training and a different one for validation (TS_86_3, TS_6_6 and TS_6_4), with the on-the-fly simulation switched off. Only the last two convolutional layers were trained (27,911 of the 903,159 parameters of the network), with spheres of 4 voxels, patches of $64^3$ voxels and a learning rate of $10^{-4}$. The β-amylase annotations were included although this class is not scored. Epoch 120 (about 17 h) was used; the private scores were 0.544, 0.532 and 0.527.

***Extended annotations.*** The challenge ground truth was curated to be clean rather than complete (Peck et al. 2026). To reduce this label noise, we inspected visually the false positives of the transfer models on the training tomograms and added to the annotations those that were clearly visible particles skipped by the ground truth. The β-amylase annotations were not extended.

***Stage 4: fine-tuning**.* Starting from epoch 120 of replicate 2 of stage 3, chosen on its validation curves, the three replicates were trained with all layers trainable on the extended annotations, with a learning rate of $10^{-5}$, ten times lower than in stage 3, and all other settings unchanged; the validation tomograms were TS_73_6, TS_5_4 and TS_69_2. Epoch 110 (about 17 h) was used; replicate 2 scored 0.721 on the private test set and 0.730 on the public one; replicates 1 and 3 scored 0.720 and 0.722 on the private test set (0.724 and 0.726 on the public one).

***Epoch selection**.* In every stage, the epoch was chosen by inspecting the training curves and submitting to Kaggle several epochs around the point where the model appeared to have stabilized, and the same epoch was used for the three replicates. Since Kaggle returns both the public and the private score of every submission, and both were considered, this amounts to tuning on the test data, more so than for the contestants, who saw only the public score during the competition (Peck et al. 2026).

**Supplementary Table S4. Simulation, training and inference settings of the CZII models.** The four stages were run in sequence, each starting from the weights of replicate 2 of the previous one; settings not listed for a stage are shared by all stages.

| Parameter | Value |
| --- | --- |
| **Simulated sample (Tetris)** | |
| Templates | apoferritin: 5 PDB models (6PXM, 6Z6U, 7A6A, 7V66, 8RQB); β-amylase: 6 (1B1Y, 1VEM, 1VEN, 6F9H, 7UPV, 8ZRZ); β-galactosidase: 6 (1F4A, 1HN1, 1JYW, 3MUZ, 4TTG, 6TSK); ribosome: 6 (4UG0, 4V6X, 6Y0G, 6Y2L, 6Z6M, 7CPU); thyroglobulin: 2 (7N4Y, 7QTQ); virus-like particle: 2 (6N4V, 8TUX) |
| NMA | 70 deformed models per species except the virus-like particle (non-linear RTB, linear for the ribosome), 20 modes, cutoff 15 Å |
| Virus-like particle | shell-like structure, filled interior, no deformations |
| Distractors | 100 PDB structures (~30 kDa – ~2 MDa) |
| Molecular weight used for balancing | apoferritin 473 kDa; β-amylase 52 kDa (monomer); β-galactosidase 454 kDa; ribosome 3,193 kDa; thyroglobulin 461 kDa; virus-like particle 2,843 kDa |
| Volume size | 4096 × 4096 × 1024 Å (packing at 16 Å/pixel, 32 Å resolution) |
| Crowding (insertion distances, voxels at 16 Å) | [1,2], [5,6], [10,11] |
| Target abundance | 5, 50, 90%, each species in turn |
| Number of volumes | 54 (53 training, 1 validation) |

| Parameter | Value |
| --- | --- |
| Output voxel size / volume size | 10 Å / 410 × 410 × 102 voxels |
| Particles (training + validation) | apoferritin 11,631; β-amylase 57,747; β-galactosidase 9,309; ribosome 1,294; thyroglobulin 7,157; virus-like particle 871 |
| **On-the-fly acquisition simulation (per patch, stages 1–2)** | |
| Ice background (Gaussian random field) | not applied |
| Maximum tilt angle / tilt step | ±30° to ±60° / 1, 2 or 3° |
| Total dose | 120–160 $e^-/Å^2$ |
| Defocus / per-tilt defocus variation | −2 to −6 µm / 0.1–0.5 µm |
| Voltage / Cs / amplitude contrast | 200 or 300 kV / 2.2–2.7 mm / 0.05–0.15 |
| Dose-dependent B-factor | 0–0.01 |
| Phase shift | 40–90° in stage 1, 20–60° in stage 2 |
| Noise (Poisson scale / Gaussian s.d.) | 0.5–1.5 / 0.75–2.0 |
| **Training (all stages)** | |
| Network / classes | DeepFinder U-Net / background + 6 species |
| Patch size / batch size / iterations per epoch | $40^3$ voxels (stages 1–2), $64^3$ voxels (stages 3–4) / 25 / 100 |
| Random shift of the patch centers | 5 voxels (stage 1), 13 voxels (stages 2–4) |
| Conventional augmentations | on (90° rotations, flips, small rotations, intensity) |
| Stage 1: simulations, easier task | simulated volumes, on-the-fly simulation on, sphere radius 6 voxels (12 for VLPs), random shift 5 voxels, all layers, learning rate $10^{-4}$, epoch 150 (~12 h) |
| Stage 2: simulations, harder task | from stage 1 replicate 2; simulated volumes, on-the-fly simulation on, sphere radius 4 voxels, all layers, learning rate $10^{-4}$, epoch 170 (~14 h) |
| Stage 3: transfer | from stage 2 replicate 2; 6 training tomograms + 1 validation (TS_86_3, TS_6_6, TS_6_4), challenge annotations, on-the-fly simulation off, sphere radius 4 voxels, last two layers (27,911 of 903,159 parameters), learning rate $10^{-4}$, epoch 120 (~17 h) |
| Stage 4: fine-tuning | from stage 3 replicate 2; 6 training tomograms + 1 validation (TS_73_6, TS_5_4, TS_69_2), annotations extended with particles missing from the ground truth, on-the-fly simulation off, sphere radius 4 voxels, all layers, learning rate $10^{-5}$, epoch 110 (~17 h) |
| **Inference** | |
| Tomograms | 485 denoised test tomograms (121 public, 364 private), 10 Å/pixel |
| Segmentation / clustering | test-time augmentation / connected components, radius equal to the target sphere radius (4 voxels) |
| Evaluation | Kaggle submission, F4, five scored species |

### Supplementary Note S5. Detailed EMPIAR-10988 results

*VPP tomograms, simulation-only models.* Without any post-processing, the three VPP models recovered 0.77 ± 0.15 of the annotated ribosomes at a precision of 0.45 ± 0.04, giving a median per-tomogram F1 of 0.57 (Supplementary Table S5). Both post-processing steps mainly improved precision. The cytosol mask removed 32% of the ribosome predictions while leaving recall almost unchanged. Thresholding alone gave a similar median F1, but at the cost of recall, because small components that correspond to true ribosomes were discarded together with the false positives. Combining both steps gave the best result, with a pooled precision of 0.77 ± 0.01, a recall of 0.70 ± 0.12 and a median per-tomogram F1 of 0.77 (Fig. 2a; Supplementary Fig. S2).

Performance was homogeneous across tomograms, with one exception. For the first two models, the per-tomogram ribosome F1 with mask and cutoff ranged from 0.72 to 0.82 in nine of the ten tomograms. TS_0008 was the most difficult tomogram for all three models (F1 0.41, 0.49 and 0.14): the predictions of the first two models were almost all correct (precision 0.96 and 0.95), but only 26% and 33% of the annotated ribosomes were found.

Two of the three models behaved almost identically, whereas the third confused the two classes. It produced 123,794 FAS predictions before post-processing (4,470 and 8,972 for the other two), of which 8,377 coincided with annotated ribosomes (147 and 795 for the other two). Its ribosome recall before post-processing was therefore lower (0.60, against 0.87 and 0.84), and its FAS class was flooded with false positives. Its loss and accuracy on the simulated validation volume were similar to those of the other two models, so that the problem only became visible on experimental data. This model accounts for most of the spread in Supplementary Fig. S2.

FAS was considerably more difficult. Before post-processing, recall was 0.51 ± 0.16 but precision only 0.03 ± 0.03, because most FAS predictions fell outside the cytosol. Masking removed 79% of them without changing recall and raised the median per-tomogram F1 from 0.05 to 0.19. Adding the size cutoff balanced precision and recall at 0.28 ± 0.13 and gave a median per-tomogram F1 of 0.26 (Fig. 2b). The best tomograms, TS_0005 and TS_0009, reached F1 scores of 0.48–0.58 with the first two models. FAS picking was limited by recall: with mask and cutoff, the first two models found only a third of the annotated FAS, which no choice of post-processing could recover.

*DEF tomograms, simulation-only models.* The three DEF models, trained on the same Tetris volumes as the VPP models with the phase plate switched off in the simulator, produced more ribosome predictions than the VPP models (Supplementary Tables S5 and S6), mostly because of the first model (164,992 predictions; 53,648 and 60,414 for the other two). Before post-processing, they recovered 0.81 ± 0.11 of the annotated ribosomes at a precision of 0.28 ± 0.12 (Supplementary Table S6). Masking removed half of the ribosome predictions without changing recall and raised the median F1 to 0.59, and thresholding alone raised it to 0.57. With both steps, precision and recall were balanced at 0.66 ± 0.04, and the median per-tomogram F1 reached 0.67 (Fig. 2c). In contrast to VPP, the three models behaved similarly, and performance was homogeneous across tomograms: the worst tomogram, TS_045, still reached F1 scores of 0.46–0.59, and the best, TS_027 and TS_029, 0.70–0.77 (Supplementary Fig. S3).

The DEF models were very conservative for FAS: they predicted only 260–429 FAS candidates over the ten tomograms, for 366 annotated particles, and recovered 0.16 ± 0.02 of them at a precision of 0.19 ± 0.05. Masking raised precision to 0.35 ± 0.06, and the cutoff to 0.41 ± 0.07, with almost no loss of recall, giving a median per-tomogram F1 of 0.15 (Supplementary Table S6). For most model and mask combinations, the pooled precision and recall curves of FAS did not intersect, because precision stayed above recall at all cutoffs, and the cutoff with the best pooled F1 was used instead (marked † in Supplementary Table S6). FAS picking was strongly tomogram-dependent: TS_029, TS_030 (Fig. 2d) and TS_043 reached F1 scores of 0.31–0.50 with all three models, whereas almost no FAS was found in TS_028 and TS_045. As in the VPP tomograms, FAS picking was limited by recall, not by precision.

*Fine-tuning on two or eight annotated VPP tomograms.* Because the on-the-fly simulation acts only as a data augmentation and the simulation-only models are otherwise trained like supervised DeepFinder (Moebel et al. 2021) networks, they can be fine-tuned on experimental annotations when these exist. Fine-tuning the first VPP model on two tomograms improved the ribosome results most before post-processing (Supplementary Table S7). Without mask or cutoff, the two-tomogram models reached a pooled precision of 0.78 ± 0.09, a recall of 0.78 ± 0.18 and a median per-tomogram F1 of 0.79, compared with 0.57 for the simulation-only models (Supplementary Table S5). With both post-processing steps, the median per-tomogram F1 reached 0.85, compared with 0.77 without fine-tuning (Supplementary Fig. S4). Two of the three two-tomogram models behaved almost identically, with a median per-tomogram F1 of 0.87 and all their test tomograms between 0.80 and 0.91. These two models also recovered the ribosomes of TS_0008, the most difficult tomogram for the simulation-only models: with mask and cutoff, its F1 rose from 0.41 for the pretrained model to 0.87 and 0.80.

The second two-tomogram model, fine-tuned on TS_0001 and validated on TS_0009, was much more conservative. Its ribosome predictions were almost all correct (precision 0.92 with the mask), but only 57% of the annotated ribosomes were found, and in TS_0008 it predicted 192 ribosomes for 2,744 annotated ones (F1 0.13). Because its precision stayed above its recall at all cutoffs, the cutoff maximizing the pooled F1 was used for its ribosomes (marked † in Supplementary Table S7). Its validation loss and F1 on TS_0009 were similar to those of the other two models, so that, as for the VPP model that confused the two classes, the problem only became visible on the test tomograms. This model accounts for the low outliers in Supplementary Fig. S4b.

For FAS, fine-tuning on two tomograms mainly removed false positives. Before post-processing, the two-tomogram models predicted 3,539 FAS on average over eight tomograms, compared with 45,745 over ten tomograms for the simulation-only models, and precision rose from 0.03 ± 0.03 to 0.10 ± 0.07 at a similar recall (0.46 ± 0.05, against 0.51 ± 0.16). Masking removed a further 57% of the FAS predictions without changing recall. With mask and cutoff, precision and recall were balanced at 0.38 ± 0.05, and the median per-tomogram F1 rose from 0.26 to 0.36 (Supplementary Table S7). FAS picking remained limited by recall: even without a cutoff, fewer than half of the annotated FAS were found.

Fine-tuning on eight tomograms gave the same ribosome results as on two, and better FAS results (Supplementary Table S7, Supplementary Fig. S4b). For ribosomes, with mask and cutoff, the median per-tomogram F1 was 0.86 (0.80–0.89), compared with 0.85 after fine-tuning on two tomograms, and pooled precision and recall were balanced at 0.86 ± 0.02. The eight-tomogram models were more consistent: none behaved like the conservative two-tomogram model, and their pooled F1 varied by ±0.02 between models, compared with ±0.09. Before post-processing, they predicted more false ribosomes (pooled precision 0.63 ± 0.19, median F1 0.72), almost all outside the cytosol of TS_0003 and TS_0007, and the mask removed most of them. For FAS, the larger number of annotated particles mainly improved recall: without a cutoff, 64 ± 13% of the annotated FAS were found, compared with 46 ± 5% after fine-tuning on two tomograms. With mask and cutoff, precision and recall were balanced at 0.52 ± 0.18, and the median per-tomogram F1 rose to 0.54 (0.24–0.70), compared with 0.36 after fine-tuning on two tomograms and 0.26 for the simulation-only models. The third split, tested on TS_0003 and TS_0007, gave the lowest values for both classes; TS_0007 contains only 617 ribosomes and 40 FAS, and its FAS F1 was 0.24. Because each eight-tomogram model was tested on only two tomograms, with 99 to 125 annotated FAS, these values rest on six per-tomogram scores and are less precise than those of the two-tomogram models.

*Fine-tuning on two or eight annotated DEF tomograms.* Fine-tuning the first DEF model on two tomograms improved the ribosome results most before post-processing, as for the VPP model (Supplementary Table S8). Without mask or cutoff, the two-tomogram models reached a pooled precision of 0.67 ± 0.05, a recall of 0.80 ± 0.08 and a median per-tomogram F1 of 0.70, compared with 0.37 for the simulation-only DEF models (Supplementary Table S6). With mask and cutoff, the median per-tomogram F1 reached 0.80 (0.65–0.86), compared with 0.67 without fine-tuning on all ten tomograms and 0.68 for the pretrained model on the same test tomograms (Supplementary Fig. S5). Unlike in the VPP setting, the three two-tomogram models behaved alike (median per-tomogram F1 0.80, 0.82 and 0.79; pooled F1 0.79 ± 0.02), including the third model, trained on TS_026, which contains only 838 annotated ribosomes. For this model, precision stayed above recall at all cutoffs for ribosomes with the mask, and the cutoff maximizing the pooled F1 was used (marked † in Supplementary Table S8). TS_045 was the most difficult tomogram for all three models (F1 0.65–0.72).

For FAS, fine-tuning mainly raised recall, since the simulation-only DEF models were very conservative. Before post-processing, the two-tomogram models predicted 1,471 FAS on average over eight tomograms, compared with 320 over ten tomograms for the simulation-only models, and recall rose from 0.16 ± 0.02 to 0.33 ± 0.15, at a precision of 0.13 ± 0.09, against 0.19 ± 0.05. With mask and cutoff, precision and recall were 0.32 ± 0.08 and 0.28 ± 0.06, and the median per-tomogram F1 rose from 0.15 to 0.27 (0.00–0.50). For the first model, the FAS curves with the mask did not intersect, and the cutoff maximizing the pooled F1 was used (†). As without fine-tuning, FAS picking was strongly tomogram-dependent: TS_029, TS_030 and TS_043 reached F1 scores of 0.27–0.50 with all the models tested on them, whereas TS_028 and TS_045 stayed at or below 0.14.

Fine-tuning on eight DEF tomograms gave slightly better ribosome results than on two, and no better FAS results (Supplementary Table S8, Supplementary Fig. S5b). For ribosomes, with mask and cutoff, the median per-tomogram F1 was 0.82 (0.78–0.87), compared with 0.67 for the pretrained model on the same test tomograms, and pooled precision and recall were balanced at 0.82 ± 0.04. As for the VPP models, the eight-tomogram models predicted more false ribosomes before post-processing (pooled precision 0.61 ± 0.11), and the mask removed part of them (pooled precision 0.74 with the mask alone). For FAS, recall without a cutoff was

0.39 ± 0.21, close to that of the two-tomogram models, and the median per-tomogram F1 with mask and cutoff was 0.26 (0.19–0.60), compared with 0.11 for the pretrained model on the same tomograms. The seven training tomograms of each model contained only 235 to 286 FAS, about half as many as in the VPP setting, and its two test tomograms only 34 to 113, so that these values rest on six per-tomogram scores of few particles each; the highest, 0.60, was in TS_029.

*Annotation issues.* Visual inspection revealed several kinds of discrepancy between picks and annotations (Supplementary Fig. S6). Some picks counted as false positives lie on visible particles that are not annotated (Supplementary Fig. S6a,b), and some annotations counted as false negatives do not correspond to a clearly visible particle (Supplementary Fig. S6c,d). Some particles are annotated both as a ribosome and as FAS: 62 of the 731 FAS annotations of the VPP tomograms lie within 5 voxels of a ribosome annotation (Supplementary Fig. S6e), against none in the DEF tomograms. Some ribosomes are annotated twice: 22 pairs of ribosome annotations of the DEF tomograms lie within 5 voxels of each other, and 158 within 8 voxels, against none and one in the VPP tomograms (Supplementary Fig. S6f); no FAS is annotated twice. Since a single pick can match only one annotation of a doubly annotated particle, the second annotation is counted as a false negative.

**Supplementary Table S5. Ribosome and FAS picking on the 10 VPP tomograms of EMPIAR-10988 with three independently trained simulation-only DeepFinder** (Moebel et al. 2021) **models (phase plate used during the on-the-fly simulation; epoch 50).** Size cutoff: minimum connected-component size (voxels), set for each model where its precision and recall curves pooled over all tomograms intersect, separately for each class and mask condition. †For at least one model the curves do not intersect, and the cutoff maximizing the pooled F1 was used instead. P, R and F1 are pooled over all tomograms and, like the number of picks, averaged over the three models (s.d. given for F1); the last column gives the median (min–max) of the per-tomogram F1 of all models (3 models × 10 tomograms). A prediction is a true positive if it lies within 10 voxels (~135 Å) of an annotation (one-to-one matching). Annotations: 25,311 ribosomes, 731 FAS. P and R: pooled value, followed by the minimum and maximum over individual tomograms of all models in parentheses.

| Class | Mask | Size cutoff (models 1/2/3) | Picks | P | R | F1 (± s.d.) | F1 median (min–max), n = 30 |
|---|---|---|---|---|---|---|---|
| Ribosome | no | none | 43,354 | 0.45 (0.22–0.87) | 0.77 (0.11–0.96) | 0.56 ± 0.05 | 0.57 (0.20–0.74) |
| Ribosome | no | 2542/2223/940 | 25,347 | 0.66 (0.43–0.94) | 0.67 (0.09–0.90) | 0.67 ± 0.08 | 0.67 (0.16–0.81) |
| Ribosome | yes | none | 29,478 | 0.66 (0.51–0.91) | 0.76 (0.11–0.95) | 0.70 ± 0.06 | 0.70 (0.20–0.80) |
| Ribosome | yes | 1797/1300/1482† | 22,835 | 0.77 (0.67–0.96) | 0.70 (0.08–0.93) | 0.73 ± 0.07 | **0.77 (0.14–0.82)** |
| FAS | no | none | 45,745 | 0.03 (0.00–0.34) | 0.51 (0.15–0.88) | 0.06 ± 0.05 | 0.05 (0.00–0.42) |
| FAS | no | 2507/3488/5314 | 692 | 0.24 (0.05–0.62) | 0.23 (0.03–0.60) | 0.23 ± 0.11 | 0.20 (0.03–0.57) |
| FAS | yes | none | 9,483 | 0.12 (0.02–0.53) | 0.51 (0.15–0.88) | 0.17 ± 0.12 | 0.19 (0.03–0.46) |

| Class | Mask | Size cutoff (models 1/2/3) | Picks | P | R | F1 (± s.d.) | F1 median (min–max), n = 30 |
|---|---|---|---|---|---|---|---|
| FAS | yes | 769/2992/5131 | 733 | 0.28 (0.05–0.70) | 0.28 (0.03–0.66) | 0.28 ± 0.13 | **0.26 (0.03–0.58)** |

**Supplementary Table S6. Ribosome and FAS picking on the 10 DEF tomograms of EMPIAR-10988 with three independently trained simulation-only DeepFinder** (Moebel et al. 2021) **models (phase plate not used during the on-the-fly simulation; epoch 100).** Size cutoff: minimum connected-component size (voxels), set for each model where its precision and recall curves pooled over all tomograms intersect, separately for each class and mask condition. †For at least one model the curves do not intersect, and the cutoff maximizing the pooled F1 was used instead. P, R and F1 are pooled over all tomograms and, like the number of picks, averaged over the three models (s.d. given for F1); the last column gives the median (min–max) of the per-tomogram F1 of all models (3 models × 10 tomograms). A prediction is a true positive if it lies within 10 voxels (~135 Å) of an annotation (one-to-one matching). Annotations: 25,901 ribosomes, 366 FAS. P and R: pooled value, followed by the minimum and maximum over individual tomograms of all models in parentheses.

| Class | Mask | Size cutoff (models 1/2/3) | Picks | P | R | F1 (± s.d.) | F1 median (min–max), n = 30 |
|---|---|---|---|---|---|---|---|
| Ribosome | no | none | 93,018 | 0.28 (0.04–0.48) | 0.81 (0.51–0.94) | 0.40 ± 0.13 | 0.37 (0.07–0.60) |
| Ribosome | no | 3566/1871/2194 | 25,861 | 0.57 (0.32–0.75) | 0.57 (0.29–0.78) | 0.57 ± 0.04 | 0.57 (0.36–0.73) |
| Ribosome | yes | none | 46,150 | 0.47 (0.29–0.62) | 0.81 (0.51–0.93) | 0.59 ± 0.05 | 0.59 (0.44–0.70) |
| Ribosome | yes | 3018/994/1637 | 25,919 | 0.66 (0.49–0.78) | 0.66 (0.39–0.82) | 0.66 ± 0.04 | **0.67 (0.46–0.77)** |
| FAS | no | none | 320 | 0.19 (0.03–0.50) | 0.16 (0.01–0.48) | 0.17 ± 0.03 | 0.11 (0.02–0.38) |
| FAS | no | 1790/1437/11† | 215 | 0.30 (0.00–0.63) | 0.15 (0.00–0.48) | 0.19 ± 0.04 | 0.10 (0.00–0.47) |
| FAS | yes | none | 170 | 0.35 (0.05–0.60) | 0.16 (0.01–0.48) | 0.22 ± 0.02 | 0.14 (0.02–0.49) |
| FAS | yes | 267/55/55† | 140 | 0.41 (0.00–0.67) | 0.15 (0.00–0.48) | 0.22 ± 0.02 | **0.15 (0.00–0.50)** |

**Supplementary Table S7. Ribosome and FAS picking on the VPP tomograms of EMPIAR-10988 after fine-tuning the first simulation-only VPP model (Supplementary Table S5) on two or eight annotated tomograms, one of which was used for validation (epoch 90).** For each setting, three models were fine-tuned on different tomograms (two tomograms, training/validation: model 1 TS_0010/TS_0007, model 2 TS_0001/TS_0009, model 3 TS_0007/TS_0006; eight tomograms, test tomograms: model 1 TS_0003/TS_0010, model 2 TS_0005/TS_0009, model 3 TS_0003/TS_0007, validation on TS_0001, TS_0008 and TS_0004), and each was tested on its remaining tomograms. Size cutoff: minimum connected-component size (voxels), set for each model where its precision and recall curves pooled over its test tomograms intersect, separately for each class and mask condition. †For at least one model the curves do not intersect, and the cutoff maximizing the pooled F1 was used instead. P, R and F1 are pooled over the test tomograms of each model and, like the number of picks, averaged over the three models of each setting (s.d. given for F1); the last column gives the median (min–max) of the per-tomogram F1 of the three models (n = 24 or 6). Because the test tomograms differ between models, between settings and from Supplementary Table S5 (10 tomograms), these comparisons are approximate. A prediction is a true positive if it lies within 10 voxels (~135 Å) of an annotation (one-to-one matching). Annotations in the test tomograms of models 1/2/3: two tomograms, 21,321/19,379/23,358 ribosomes and 625/566/616 FAS; eight tomograms, 5,802/7,053/3,046 ribosomes and 125/122/99 FAS. P and R: pooled value, followed by the minimum and maximum over individual tomograms of all models in parentheses.

| Class | Mask | Size cutoff (models 1/2/3) | Picks | P | R | F1 (± s.d.) | F1 median (min–max) |
|---|---|---|---|---|---|---|---|
| **Fine-tuned on 2 tomograms, tested on the remaining 8 (3 models; n = 24)** | | | | | | | |
| Ribosome | no | none | 22,337 | 0.78 (0.50–0.94) | 0.78 (0.07–0.94) | 0.77 ± 0.06 | 0.79 (0.13–0.88) |
| Ribosome | no | 930/1/506† | 19,161 | 0.85 (0.69–0.95) | 0.75 (0.07–0.93) | 0.79 ± 0.08 | 0.82 (0.13–0.89) |
| Ribosome | yes | none | 19,755 | 0.87 (0.74–0.96) | 0.78 (0.07–0.94) | 0.81 ± 0.09 | 0.84 (0.13–0.90) |
| Ribosome | yes | 576/1/106† | 18,898 | 0.89 (0.77–0.96) | 0.77 (0.07–0.93) | 0.81 ± 0.09 | 0.85 (0.13–0.91) |
| FAS | no | none | 3,539 | 0.10 (0.01–0.41) | 0.46 (0.23–0.81) | 0.16 ± 0.09 | 0.18 (0.03–0.51) |
| FAS | no | 638/1359/1304 | 605 | 0.34 (0.14–0.60) | 0.34 (0.05–0.76) | 0.34 ± 0.06 | 0.31 (0.10–0.63) |
| FAS | yes | none | 1,512 | 0.24 (0.06–0.49) | 0.46 (0.23–0.81) | 0.29 ± 0.11 | 0.32 (0.11–0.55) |
| FAS | yes | 5/1123/372 | 603 | 0.38 (0.16–0.60) | 0.38 (0.09–0.81) | 0.38 ± 0.05 | 0.36 (0.16–0.58) |
| **Fine-tuned on 8 tomograms, tested on the remaining 2 (3 models; n = 6)** | | | | | | | |
| Ribosome | no | none | 7,434 | 0.63 (0.41–0.88) | 0.89 (0.76–0.91) | 0.73 ± 0.12 | 0.72 (0.56–0.87) |
| Ribosome | no | 1440/164/1398 | 5,307 | 0.83 (0.71–0.90) | 0.84 (0.65–0.88) | 0.83 ± 0.03 | 0.84 (0.68–0.87) |
| Ribosome | yes | none | 5,727 | 0.82 (0.74–0.91) | 0.89 (0.74–0.91) | 0.85 ± 0.02 | 0.85 (0.80–0.89) |
| Ribosome | yes | 1074/35/649 | 5,301 | 0.86 (0.83–0.92) | 0.86 (0.70–0.89) | 0.86 ± 0.02 | 0.86 (0.80–0.89) |
| FAS | no | none | 2,277 | 0.08 (0.01–0.23) | 0.64 (0.33–0.79) | 0.13 ± 0.15 | 0.15 (0.02–0.36) |
| FAS | no | 2493/1789/2589 | 115 | 0.47 (0.26–0.72) | 0.47 (0.10–0.71) | 0.47 ± 0.20 | 0.50 (0.16–0.67) |
| FAS | yes | none | 529 | 0.15 (0.07–0.28) | 0.64 (0.33–0.79) | 0.24 ± 0.10 | 0.32 (0.13–0.37) |
| FAS | yes | 2242/1724/2169 | 115 | 0.52 (0.30–0.75) | 0.52 (0.15–0.71) | 0.52 ± 0.18 | 0.54 (0.24–0.70) |

**Supplementary Table S8. Ribosome and FAS picking on the DEF tomograms of EMPIAR-10988 after fine-tuning the first simulation-only DEF model (Supplementary Table S6) on two or eight annotated tomograms, one of which was used for validation (epoch 40 for two tomograms, epoch 90 for eight).** For each setting, three models were fine-tuned on different tomograms (two tomograms, training/validation: model 1 TS_041/TS_037, model 2 TS_028/TS_026, model 3 TS_026/TS_034; eight tomograms, test tomograms: model 1 TS_026/TS_041, model 2 TS_026/TS_029, model 3 TS_028/TS_034, validation on TS_028, TS_037 and TS_041), and each was tested on its remaining tomograms. Size cutoff: minimum connected-component size (voxels), set for each model where its precision and recall curves pooled over its test tomograms intersect, separately for each class and mask condition. †For at least one model the curves do not intersect, and the cutoff maximizing the pooled F1 was used instead. P, R and F1 are pooled over the test tomograms of each model and, like the number of picks, averaged over the three models of each setting (s.d. given for F1); the last column gives the median (min–max) of the per-tomogram F1 of the three models (n = 24 or 6).

Because the test tomograms differ between models, between settings and from Supplementary Table S6 (10 tomograms), these comparisons are approximate. A prediction is a true positive if it lies within 10 voxels (~135 Å) of an annotation (one-to-one matching). Annotations in the test tomograms of models 1/2/3: two tomograms, 21,442/19,758/21,280 ribosomes and 326/274/313 FAS; eight tomograms, 3,651/3,735/9,088 ribosomes and 34/58/113 FAS. P and R: pooled value, followed by the minimum and maximum over individual tomograms of all models in parentheses.

| Class | Mask | Size cutoff (models 1/2/3) | Picks | P | R | F1 (± s.d.) | F1 median (min–max) |
|---|---|---|---|---|---|---|---|
| **Fine-tuned on 2 tomograms, tested on the remaining 8 (3 models; n = 24)** | | | | | | | |
| Ribosome | no | none | 25,155 | 0.67 (0.42–0.80) | 0.80 (0.55–0.93) | 0.73 ± 0.01 | 0.70 (0.57–0.83) |
| Ribosome | no | 354/1231/1 | 20,873 | 0.74 (0.49–0.87) | 0.74 (0.50–0.88) | 0.74 ± 0.02 | 0.70 (0.62–0.84) |
| Ribosome | yes | none | 21,296 | 0.78 (0.68–0.87) | 0.80 (0.54–0.92) | 0.79 ± 0.02 | 0.79 (0.65–0.86) |
| Ribosome | yes | 22/732/1† | 20,004 | 0.81 (0.69–0.88) | 0.78 (0.54–0.90) | 0.79 ± 0.02 | 0.80 (0.65–0.86) |
| FAS | no | none | 1,471 | 0.13 (0.00–0.31) | 0.33 (0.00–0.76) | 0.16 ± 0.08 | 0.12 (0.00–0.38) |
| FAS | no | 48/2256/116 | 307 | 0.26 (0.00–0.57) | 0.26 (0.00–0.53) | 0.26 ± 0.05 | 0.23 (0.00–0.45) |
| FAS | yes | none | 538 | 0.23 (0.00–0.64) | 0.33 (0.00–0.76) | 0.24 ± 0.04 | 0.25 (0.00–0.46) |
| FAS | yes | 92/1920/1† | 269 | 0.32 (0.00–0.78) | 0.28 (0.00–0.55) | 0.29 ± 0.06 | 0.27 (0.00–0.50) |
| **Fine-tuned on 8 tomograms, tested on the remaining 2 (3 models; n = 6)** | | | | | | | |
| Ribosome | no | none | 7,504 | 0.61 (0.38–0.76) | 0.88 (0.82–0.93) | 0.72 ± 0.07 | 0.72 (0.53–0.82) |
| Ribosome | no | 1198/1764/519 | 5,500 | 0.78 (0.63–0.87) | 0.78 (0.68–0.86) | 0.78 ± 0.06 | 0.74 (0.70–0.85) |
| Ribosome | yes | none | 6,366 | 0.74 (0.68–0.84) | 0.88 (0.82–0.93) | 0.80 ± 0.03 | 0.79 (0.76–0.87) |
| Ribosome | yes | 715/1384/340 | 5,497 | 0.82 (0.78–0.87) | 0.82 (0.77–0.87) | 0.82 ± 0.04 | 0.82 (0.78–0.87) |
| FAS | no | none | 381 | 0.07 (0.05–0.13) | 0.39 (0.22–0.74) | 0.12 ± 0.01 | 0.11 (0.09–0.17) |
| FAS | no | 973/2008/1296 | 69 | 0.27 (0.14–0.44) | 0.27 (0.14–0.50) | 0.27 ± 0.12 | 0.21 (0.15–0.47) |
| FAS | yes | none | 156 | 0.18 (0.11–0.29) | 0.39 (0.22–0.74) | 0.23 ± 0.05 | 0.21 (0.18–0.31) |
| FAS | yes | 24/1681/716 | 68 | 0.33 (0.19–0.55) | 0.33 (0.14–0.67) | 0.33 ± 0.18 | 0.26 (0.19–0.60) |

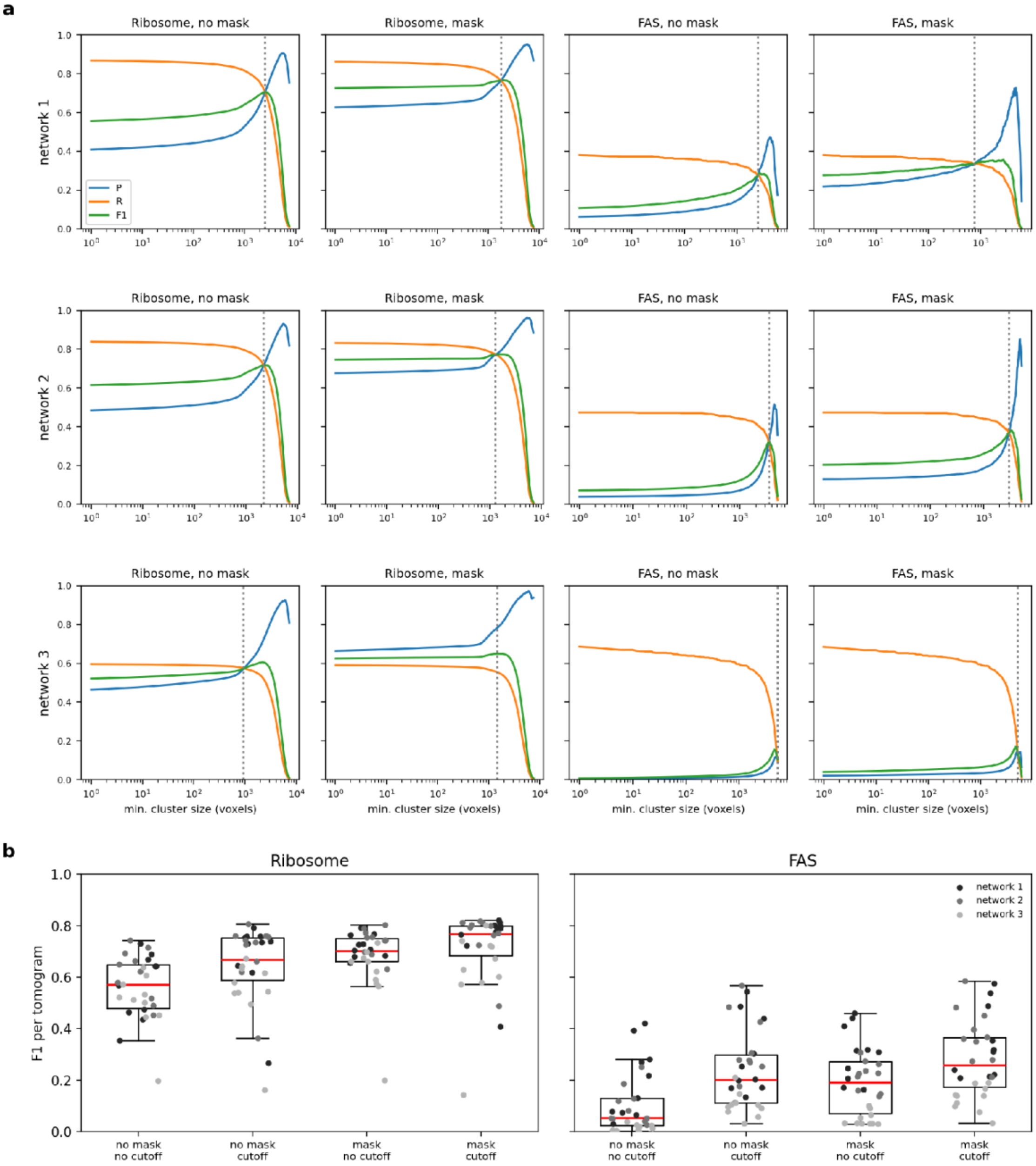


**Supplementary Fig. S2. Precision, recall and F1 of the simulation-trained Template Learning models for VPP data. a,** Precision (P), recall (R) and F1 as a function of the minimum cluster size, pooled over the 10 VPP tomograms of EMPIAR-10988, for each of the three independently trained models (rows), for ribosomes and FAS without and with the cytosol mask. The dotted line marks the cutoff of each model reported in Supplementary Table S5. **b,** Per-tomogram F1 scores of the three models (n = 30; dots shaded by model), without and with the cytosol mask and the size cutoff. Red lines, median; box edges, 25th and 75th percentiles; whiskers, 1.5 × interquartile range.

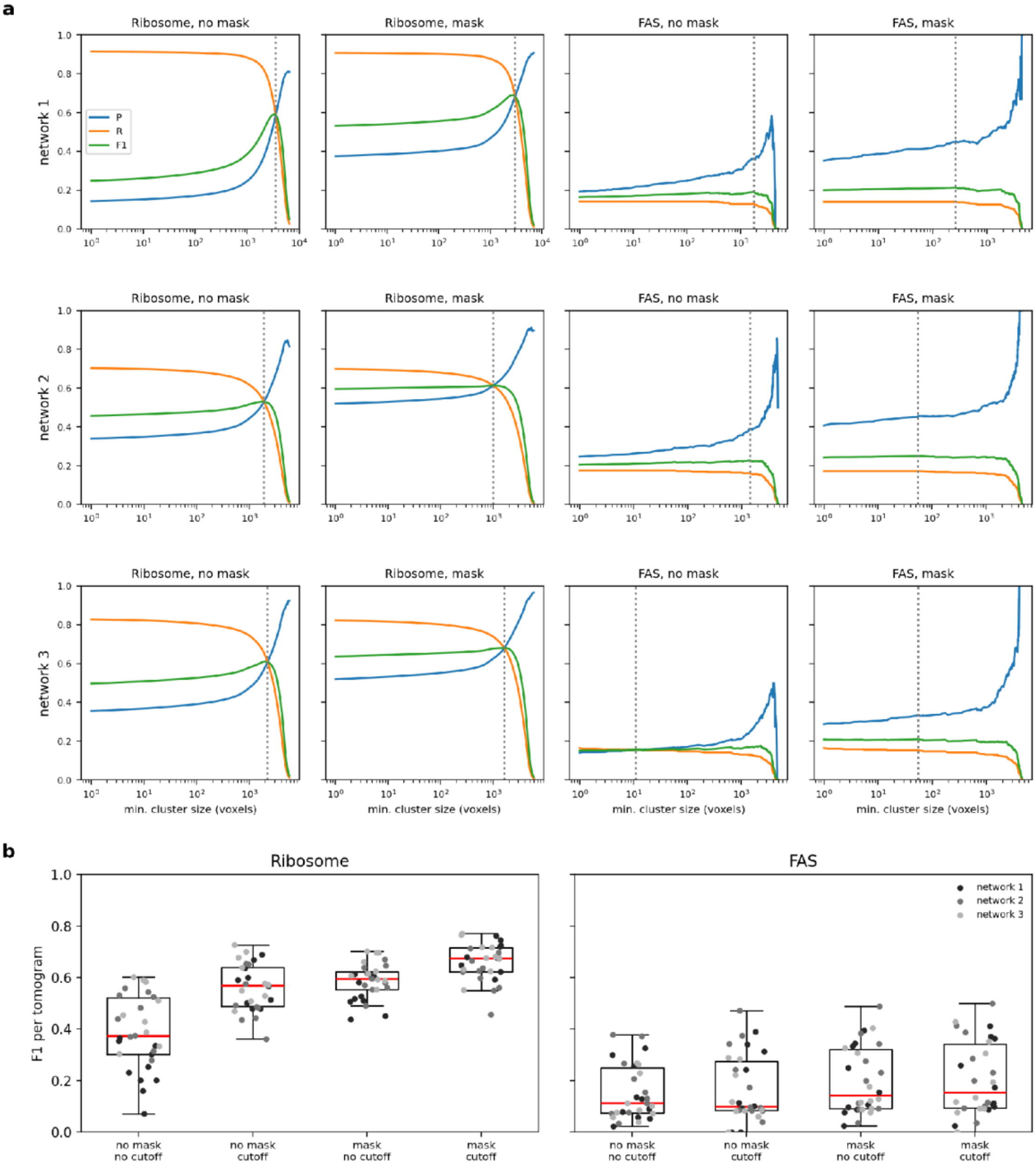


**Supplementary Fig. S3. Precision, recall and F1 of the simulation-trained Template Learning models for DEF data. a,** Precision (P), recall (R) and F1 as a function of the minimum cluster size, pooled over the 10 DEF tomograms of EMPIAR-10988, for each of the three independently trained models (rows), for ribosomes and FAS without and with the cytosol mask. The dotted line marks the cutoff of each model reported in Supplementary Table S6. **b,** Per-tomogram F1 scores of the three models ($n = 30$; dots shaded by model), without and with the cytosol mask and the size cutoff. Red lines, median; box edges, 25th and 75th percentiles; whiskers, 1.5 × interquartile range.

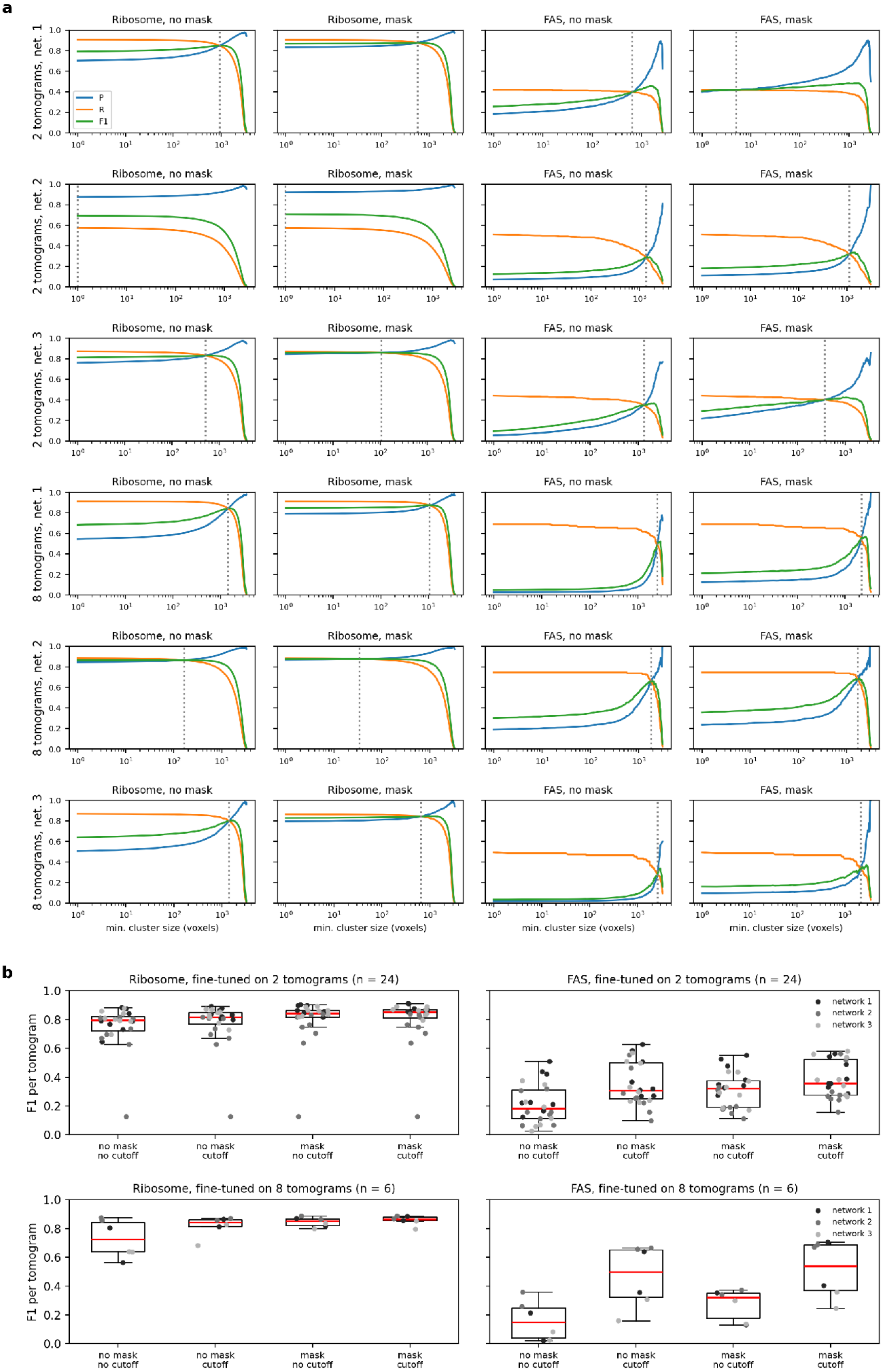


**Supplementary Fig. S4. Precision, recall and F1 of the fine-tuned Template Learning models for VPP data. a,** Precision (P), recall (R) and F1 as a function of the minimum cluster size, pooled over the test tomograms of each fine-tuned model (rows; Supplementary Table S7): three models fine-tuned on two tomograms and tested on the remaining eight, and three fine-tuned on eight tomograms and tested on the remaining two, for ribosomes and FAS without and with the cytosol mask. The dotted line marks the cutoff of each model reported in Supplementary Table S7. **b,** Per-tomogram F1 scores of the models fine-tuned on two tomograms (top, $n = 24$) and on eight tomograms (bottom, $n = 6$), for ribosomes (left) and FAS (right), without and with the cytosol mask and the size cutoff; dots are shaded by model. Red lines, median; box edges, 25th and 75th percentiles; whiskers, 1.5 × interquartile range.

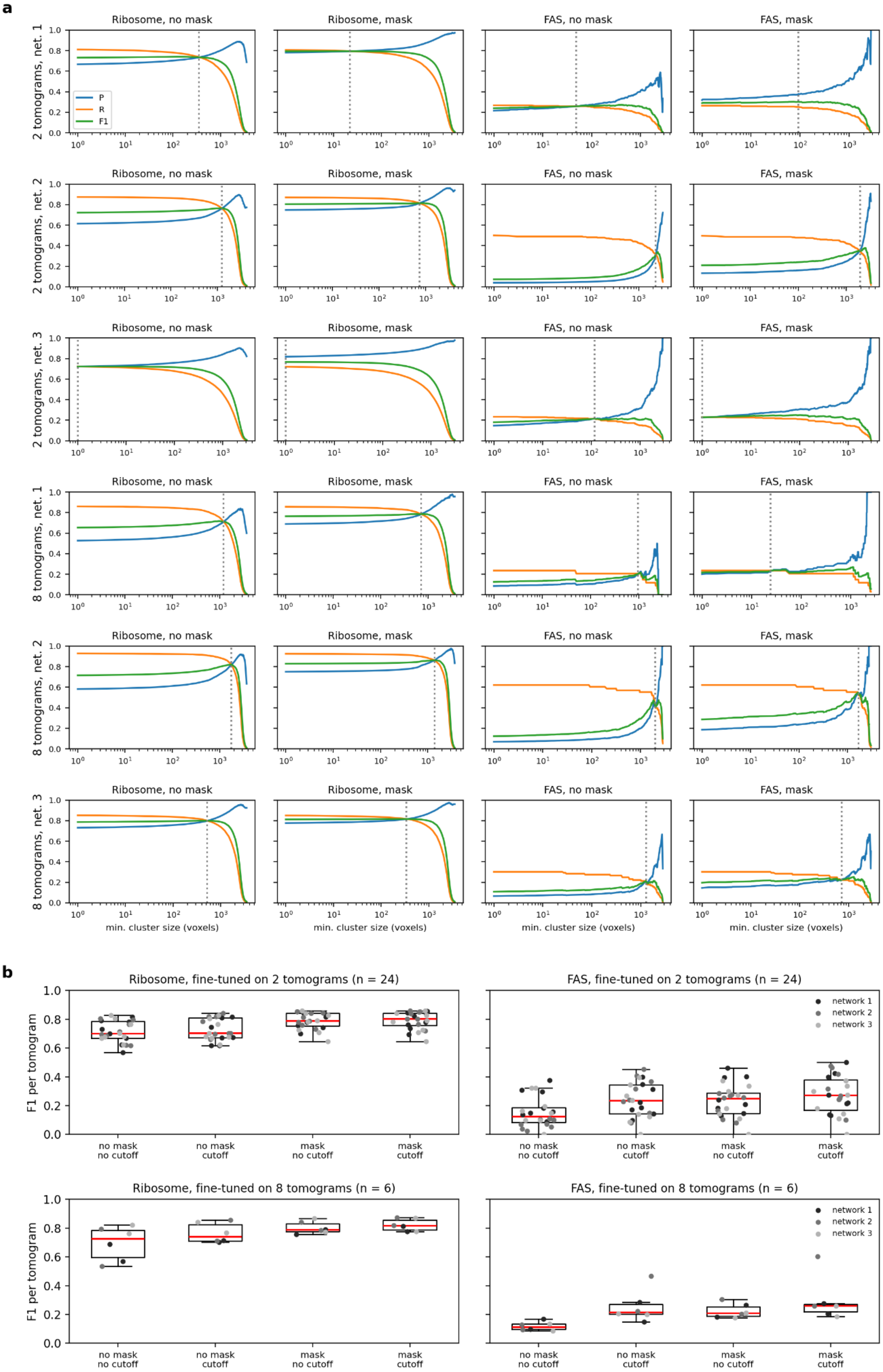


**Supplementary Fig. S5. Precision, recall and F1 of the fine-tuned Template Learning models for DEF data. a,** Precision (P), recall (R) and F1 as a function of the minimum cluster size, pooled over the test tomograms of each fine-tuned model (rows; Supplementary Table S8): three models fine-tuned on two tomograms and tested on the remaining eight, and three fine-tuned on eight tomograms and tested on the remaining two, for ribosomes and FAS without and with the cytosol mask. The dotted line marks the cutoff of each model reported in Supplementary Table S8. **b,** Per-tomogram F1 scores of the models fine-tuned on two tomograms (top, n = 24) and on eight tomograms (bottom, n = 6), for ribosomes (left) and FAS (right), without and with the cytosol mask and the size cutoff; dots are shaded by model. Red lines, median; box edges, 25th and 75th percentiles; whiskers, 1.5 × interquartile range.

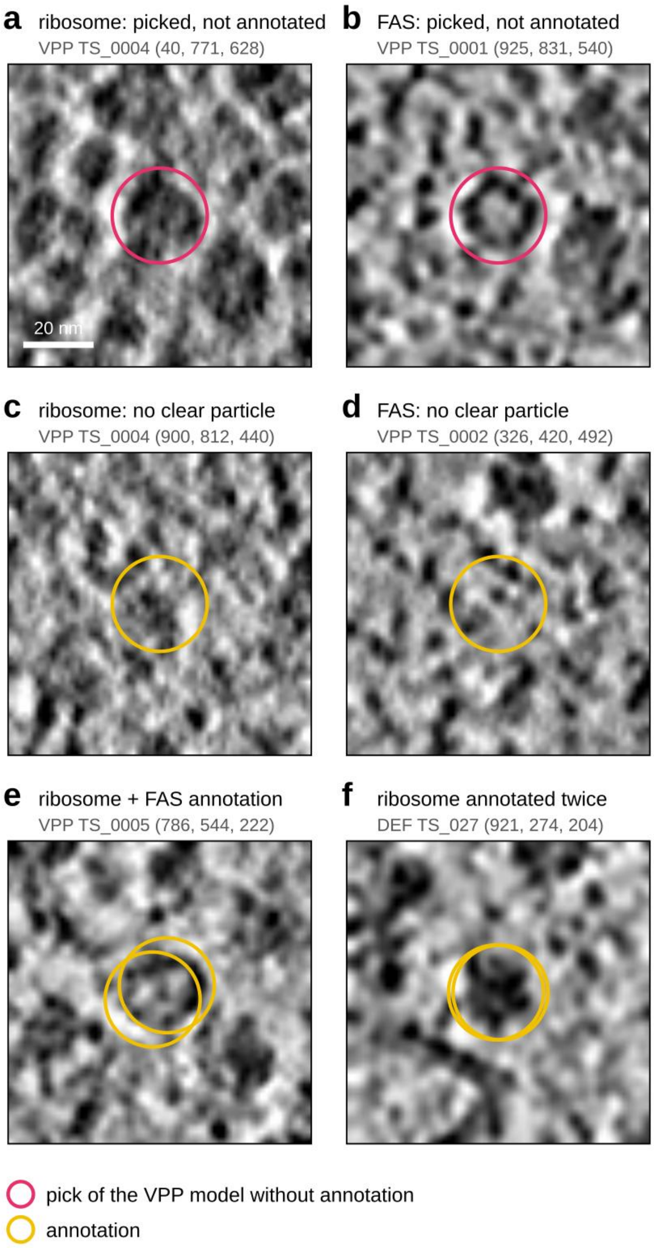



**Supplementary Fig. S6. Examples of annotation issues in EMPIAR-10988.** Sum of 7 slices (~94 Å) centered on the particle; 64 × 64-voxel crops (~86 nm), Gaussian-filtered ($\sigma$ = 0.7 voxel for VPP, 1.2 for DEF). **a, b,** Visible particles picked by the first simulation-only VPP model (cytosol mask and size cutoff applied) but not annotated: a ribosome pick (**a**) and a FAS pick (**b**), with no ribosome or FAS annotation within 20 voxels. **c, d,** Annotations missed by the same model that do not correspond to a clearly visible particle. **e,** A particle annotated both as a ribosome and as FAS (annotations less than 5 voxels apart; VPP). **f,** A ribosome annotated twice (two annotations less than 5 voxels apart; DEF). Coordinates are voxel indices (x, y, z) of the tomogram. Examples **a–d** were chosen by visual inspection among randomly drawn candidates. Scale bar, 20 nm.
